# GAINS: a resource of spontaneous tumors in genetically diverse aged mice that display the spectrum of early human lung cancer

**DOI:** 10.64898/2026.12.01.770536

**Authors:** Adam Thiesen, Javad Noorbakhsh, Sema Akkurt, Ardian Ferraj, Kevin Koegel, Alicia Warren, Peter Reifsnyder, Susan Sheehan, Juan Martinez Villalobos, Jessica K. Wong, Todd Sheridan, Emily L. Jocoy, Te-Chia Wu, Paul Robson, A. Phillip West, Olga Anczukow, Katerina Politi, Karolina Palucka, Jeffrey H. Chuang, Ron Korstanje

## Abstract

Aging is the primary risk factor for lung cancer, yet most experimental models rely on induced tumors in young, inbred animals, limiting our understanding of natural tumor evolution. Here, we present the Genetic and Aging Influences on Neoplastic Susceptibility (GAINS) resource: 2,416 neoplasms from 38 tissue types collected from 1,135 aged (24-month-old), genetically diverse UM-HET3 and Diversity Outbred (DO) mice, with scanned H&E slides, blood smears and fecal samples. As a demonstration, we characterized spontaneous lung neoplasms, which developed in approximately 40% of animals, with malignant adenocarcinomas in 17% of those examined histologically and significant differences in frequency between males and females. Targeted sequencing of lung samples revealed oncogenic driver mutations congruent to drivers in human lung cancers (recurrent *Kras* G12C and G12D mutations, and single tumors with G13R, Q61R or *Braf* V637E), with specific driver mutations arising exclusively in either the UM-HET3 or DO mating populations. Spatial transcriptomics of lung neoplasms revealed a conserved AT2-like tumor cell state, resembling the earliest tumor state in the *Kras*/*Trp53* (KP) mouse model, from which heterogeneous states with increased plasticity and malignancy appear to emerge. Recurrent malignant transcriptional states included known human lung tumor programs such as gastric mucinous differentiation and epithelial-to-mesenchymal transition, and these states correlated with worse survival when mapped to human TCGA lung adenocarcinoma cohorts. These findings establish spontaneous tumors in genetically diverse, aged mice as a biologically relevant model for early human cancers and their sequelae.

## INTRODUCTION

Lung cancer remains one of the most common malignancies and the leading cause of cancer-related death worldwide^1^. Although incidence has declined due to successful smoking cessation efforts, a substantial disease burden persists among non- or never-smokers^2^. In addition to environmental exposures, aging is the most significant risk factor for cancer, including lung cancer^3^. With advancing age, cells accumulate genetic mutations from endogenous processes and external insults, while the capacity for DNA repair declines and immune surveillance weakens^4^. Aging tissues also undergo structural and inflammatory changes that can promote tumor initiation and progression. Consistent with these observations, lung cancer incidence rises sharply with age, particularly beginning in the fifth decade of life^5^.

Despite the clear importance of aging, most experimental cancer studies rely on induced tumor models in young animals. Traditional approaches include genetically engineered mouse models (GEMMs)^6^ or carcinogen-based systems^7^, typically in inbred strains such as C57BL/6 or BALB/c mice. These models have provided important insights into tumor biology but have notable limitations. For one, tumors initiated through predefined genetic alterations are nonideal for understanding how spontaneous tumors originate and evolve. Moreover, commonly used GEMMs, such as the B6.129-*Kras ^tm4Tyj^ Trp53^tm1Brn^*/J (KP) model^8^, rely on combinations of mutations that are not strongly co-occurring in human lung cancers, e.g. a recent study of 4,109 human lung adenocarcinomas found *KRAS* and *TP53* mutations co-occurred in only 12% of samples^9^. Lastly, although inbred mouse strains are valuable for reproducible hypothesis testing, they do not fully recapitulate the diverse genetics of human tumors. It remains unclear whether carcinogen-induced models or GEMMs in inbred strains can distinguish processes arising from aging and genetic diversity.

In contrast, it is well documented that spontaneous lung lesions can develop in various mouse strains at advanced ages, typically beyond 18 months^10,11^. However, these lesions have not been thoroughly characterized in terms of their histological diversity, clonal evolution, or molecular features. Also, prior studies suggest that *Kras* mutations alone rarely drive tumor progression beyond benign adenomas in traditional models^12^, leaving gaps in our understanding of how malignant transformation occurs in aging tissues.

To address these limitations, we initiated the Genetic and Aging Influences on Neoplastic Susceptibility (GAINS) study, a large-scale effort to investigate spontaneous tumor development in aged, genetically diverse mouse populations. UM-HET3 and Diversity Outbred (DO) mice are two genetically diverse mouse populations used to study aging in a way that better reflects human variation than single inbred strains (Figure 1A). UM-HET3 mice are a four-way cross produced by mating CByB6F1 mothers with C3D2F1 fathers. No two animals are identical, yet each shares half its genome with every other mouse in the population, and the same diversity can be regenerated at any time from the parental strains^13^. DO mice are derived from the eight founder strains of the Collaborative Cross and are maintained as a continuously outbred population^14^. They are highly heterozygous (about 87.5% of the genome), which is similar to human populations, so every DO mouse is genetically unique. The founder strains also differ in their mitochondrial DNA, which allows researchers to examine how mitochondrial variation affects aging. Using UM-HET3 and DO mice at 24 months of age (approximately equivalent to 70 human years), we collected 2,416 neoplasms from 1,135 animals across multiple tissues. This resource provides a unique opportunity to study the interplay between aging, genetic background, and cancer susceptibility. As proof of principle, we analyzed a set of lung neoplasms across DO and UM-HET3 mice to evaluate the characteristics of spontaneously arising lung adenocarcinomas, including their driver mutations and cellular states.

**Figure 1:**
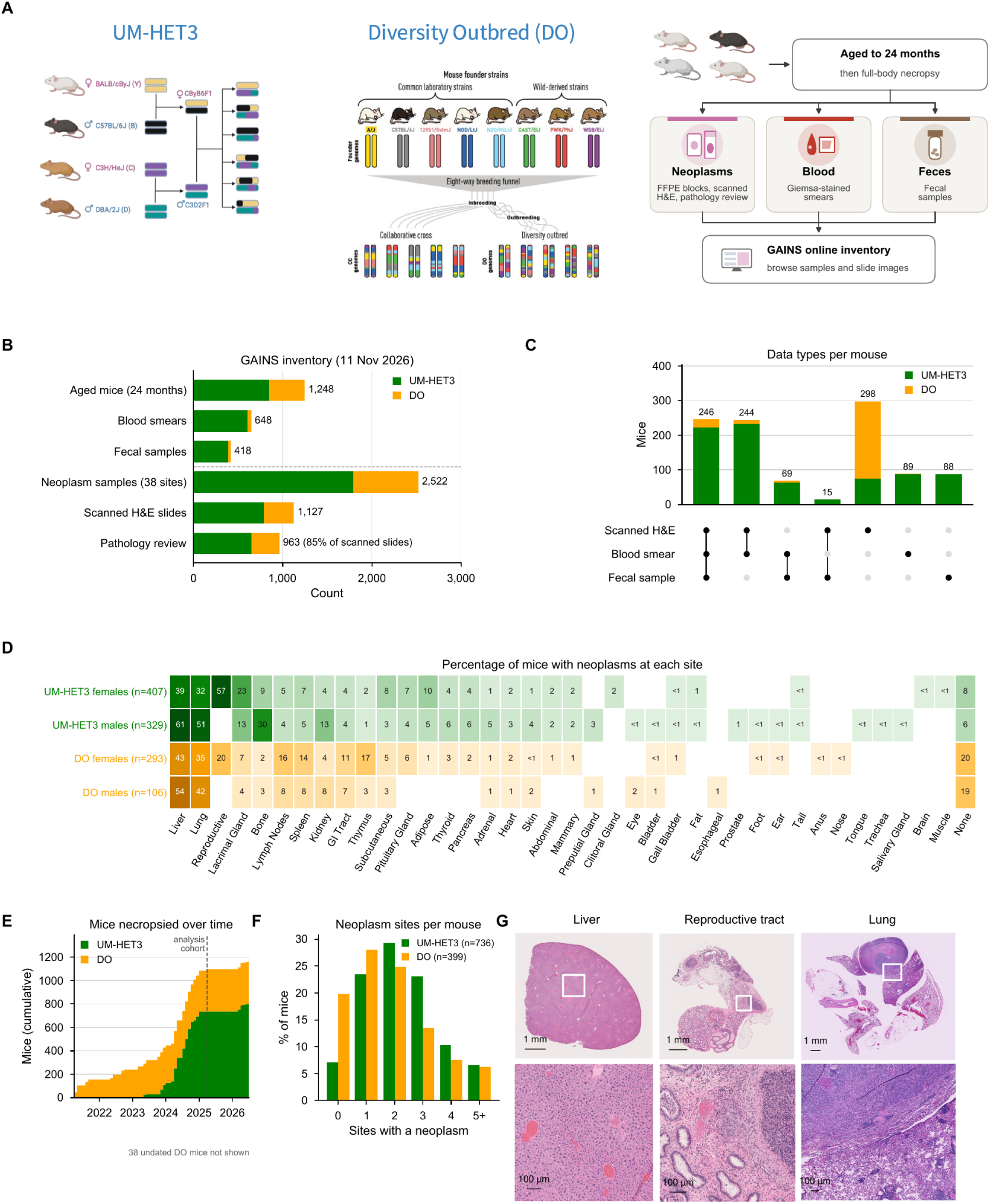
The GAINS resource of spontaneous tumors in aged, genetically diverse mice. A) Diagram of UM-HET3 (left) and DO (middle) breeding procedure and the cohorts used for the aging experiments. (right) Schematic of GAINS inventory. B) Samples and data in the GAINS inventory (11 November 2026), by breeding population C) Combinations of data types available per mouse D) Percentage of mice with neoplasms recorded at necropsy at each site, by population and sex, for the analysis cohort (mice necropsied through March 2025). “None” indicates mice without a recorded neoplasm E) Cumulative number of mice necropsied over time, by population. The dashed line marks the end of the analysis cohort used in this study (March 2025); 38 DO mice without a collection date are not shown F) Number of sites with a neoplasm per mouse, by population, for the analysis cohort (mice with five or more sites pooled) G) Left to right: Representative liver tumor, reproductive tumor, and lung tumor found in aged mice at necropsy, with magnified ROIs at the bottom.

The GAINS resource comprises more than 2,400 paraffin-embedded neoplasm samples and more than 1100 scanned H&E slides from 1,135 animals, alongside Giemsa-stained blood smears and fecal samples. The sample inventory and images are available at [https://www.jax.org/research-and-faculty/resources/genetic-and-aging-influences-on-neoplastic-susceptibility], and samples are available to the community upon request. Using lung as a case study, we show that genetically diverse mice frequently develop spontaneous lung neoplasms with age, many of which are malignant adenocarcinomas, and that these tumors share key molecular features with human lung adenocarcinomas, providing a system in which age-associated cancer behaviors can be studied in an unbiased fashion.

## RESULTS

### The GAINS resource

GAINS is built from full-body necropsies of UM-HET3 and DO mice aged to 24 months (**Figure 1A**). Suspected neoplasms were kept as paraffin blocks with scanned H&E slides, and the collection also includes Giemsa-stained blood smears and fecal samples (**Figure 1B, C**). As of November 2026 the collection holds 1,248 mice (**Figure 1B**); the analyses below use the 1,135 mice necropsied through March 2025. The inventory can be browsed online, and samples are available to the community on request (Resource availability).

### Population and sex differences in tissue distributions of neoplasms

A total of 2,416 neoplasms were identified during full body necropsy across 1,135 animals derived from two genetically diverse outbred mouse populations (DO and UM-HET3) at 24 months of age (**Figure 1A**), encompassing 38 distinct organs and anatomical sites (**Figure 1D**), from necropsies performed between March 2021 and March 2025 (F**igure 1E**). Most mice had neoplasms at more than one site (69% of UM-HET3 and 52% of DO mice), while 20% of DO mice and 7% of UM-HET3 mice had none (**Figure 1F**). Neoplastic lesions occurred across diverse tissues (**Figure 1G**), with the highest number of lesions occurring in the liver and lung. Other common sites included lymph nodes, bone, GI tract, spleen, lacrimal gland, and kidney. Comparative analysis revealed notable differences between the DO and UM-HET3 populations, as well as sex-specific variation in tumor distribution. For instance, thymic masses were observed at necropsy in approximately 17% of DO females but were rare (<5%) in DO males as well as male and female UM-HET3 mice. In contrast, hepatic neoplasms were common in both sexes across both populations (>35% in every cohort), with a higher incidence in UM-HET3 males.

### Population and sex differences in lung neoplasm frequencies

To understand whether these spontaneous mouse neoplasms are useful models of human cancers, we performed a focused analysis of lung-specific tumors. We chose to focus on lung because it was the organ with the second-most mouse neoplasms and because it is the most common cause of human cancer death. In pulmonary neoplasms (**Table 1**), the prevalence of lesions was comparable between the UM-HET3 (40.8%) and DO (37.3%) cohorts (p=0.28; Fisher’s exact test). However, a pronounced sex-specific disparity was observed in the UM-HET3 population, with incidence rates of 51.4% in males and 32.2% in females (p= 2×10^-7^; Fisher’s exact test, **Figure 2A**), compared to a smaller difference in the DO cohort (42.5% in males versus 35.5% in females; p=0.2; Fisher’s exact test, **Figure 2A**). H&Es for these neoplasms from 426 of the 449 mice (Table 1) were evaluated histopathologically by a certified mouse pathologist for adenoma or adenocarcinoma status (Figure 2B). Lung adenocarcinomas were found in 21.5% of examined DO mice, with similar proportions in males and females (p=0.8; Fisher’s exact test, **Figure 2A**). UM-HET3 mice had a lower overall rate of adenocarcinomas (15.1%), although the difference between populations was not significant (p=0.13; Fisher’s exact test), and showed a marked sex-related difference (p=0.005; Fisher’s exact test), with higher prevalence in males (20.4%) than in females (8.1%) **(Figure 2A)**.

**Figure 2:**
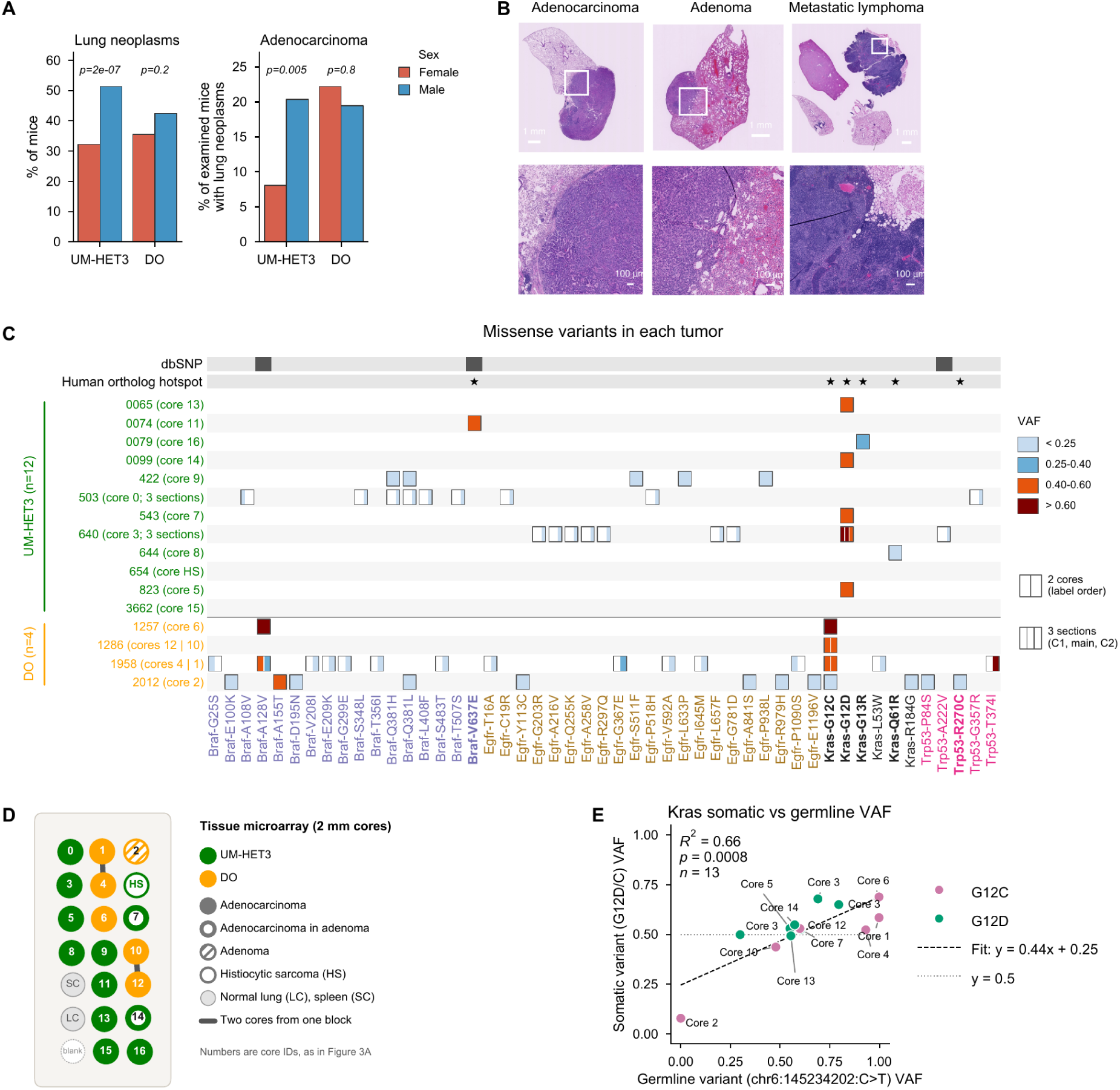
Aged mice spontaneously develop lung tumors with human genomic characteristics. A) Percentage of mice with lung neoplasms (left), and percentage of adenocarcinoma among examined mice with lung neoplasms (right), by sex and population B) Left to right: Representative adenocarcinoma, adenoma, and metastatic lymphoma found in the lungs of aged mice at necropsy. Bottom: magnified images of the tumor cell morphology. C) Missense variants in *Kras*, *Braf*, *Egfr* and *Trp53* in each tumor. Each filled cell is a variant call that passed the variant-calling filters, colored by allele frequency (VAF). Tumors with several sequenced samples are split into one strip per sample: two cores in the order given in the row label, or three sections of one core (C1, main, C2); a white strip means no call in that sample. Presence in dbSNP and cancer hotspots are shown for each variant. Row labels give the mouse ID and the core ID (panel D). D) Layout of the lung tissue microarray (2 mm cores), consistent with Figure 3A. Cores are colored by population and marked by the pathologist’s annotation; bars join the two cores taken from the same tissue block. LC: normal lung control, SC: normal spleen control. The numbers are the core IDs used throughout the figures and text. E) Association between VAF of a *Kras* recurrent somatic mutation against a putative germline variant, providing evidence for correlated copy number changes. The dotted horizontal line marks the 50% allele frequency, and the dashed line is the regression line. Each dot is a sequencing run, with some cores having replicates from different sub-fragments.

**Table 1.** Lung neoplasms in the UM-HET3 and DO mouse populations. Mice necropsied through March 2025. Examined: mice whose lung neoplasm was examined histologically; adenoma and ADC percentages are of examined mice. ADC: adenocarcinoma.

| **Cohort** | **Animals** | **Neoplasms** | **% Neoplasms** | **Examined** | **Adenoma** | **% Adenoma** | **ADC** | **% ADC** |
|---|---|---|---|---|---|---|---|---|
| **UM-HET3** | **736** | **300** | **40.8** | **291** | **147** | **50.5** | **44** | **15.1** |
| Female | 407 | 131 | 32.2 | 124 | 52 | 41.9 | 10 | 8.1 |
| Male | 329 | 169 | 51.4 | 167 | 95 | 56.9 | 34 | 20.4 |
| **DO** | **399** | **149** | **37.3** | **135** | **40** | **29.6** | **29** | **21.5** |
| Female | 293 | 104 | 35.5 | 99 | 29 | 29.3 | 22 | 22.2 |
| Male | 106 | 45 | 42.5 | 36 | 11 | 30.6 | 7 | 19.4 |

### Mouse spontaneous lung tumors contain human oncogenic driver mutations determined by genetic background

We next compared the genetic similarity of spontaneous mouse lung neoplasms to human lung adenocarcinomas (LUADs). Human LUADs frequently contain mutations in recurrent oncogenic drivers, such as *KRAS*, *EGFR*, *ALK*, *BRAF*, and *TP53*. To evaluate whether similar mutations are present in the neoplasms in aged mice, we profiled a subset of samples from UM-HET3 and DO mice by DNA sequencing. To organize these samples and maximize the ability to perform high-throughput sequencing and downstream multiomics, we embedded them into a tissue microarray (2mm spot diameters; Figure 2D). To sequence the same regions profiled for gene expression, we extracted DNA from each TMA region of interest; the small size of these regions and formalin fixation limited the amount of tumor DNA. Therefore, we performed targeted DNA amplicon sequencing of mouse orthologs of four of the most common oncogenic drivers in lung cancer: *Egfr*, *Kras*, *Braf*, and *Trp53*. This process yielded profiles for 18 samples from 16 mice (n=12 UM-HET3, n=4 DO). Samples were chosen based on pathologist evaluations of H&Es, with the set comprising 14 pathologist-designated adenocarcinomas, 3 adenomas, and one histiocytic sarcoma (**Table S1**; core IDs in Figure 2D). Additionally, for two mice, two cores were taken from the same tissue block to assess heterogeneity between regions. Mutational profiles were computed with respect to the C57BL/6 mouse reference sequence (mm10).

Mutational profiles indicated a high burden of sequence variation, revealing both recurrent somatic mutations and background strain-specific polymorphisms (**Figure 2C**). We identified known oncogenic somatic *Kras* mutations, including point mutations orthologous to common human lung adenocarcinoma drivers: c.34G>T (p.G12C, associated with smoking), c.35G>A (p.G12D, associated with non-smoking), c.37G>C (p.G13R), and c.182A>G (p.Q61R) (**Table 2**). *Kras* G12C or G12D mutations were observed not only in samples assessed as adenocarcinomas, but also those assessed as adenomas (mice 0099, 543, and 2012 in **Table 2**). Two cores were extracted from each of two mice (cores 10 and 12 from mouse 1286; cores 1 and 4 from mouse 1958). In both cases, the *Kras* mutations were concordant between cores from the same tissue block. Most cores carried a single *Kras* missense mutation, with the exceptions being core 1 (G12C and L53W) and core 2 (G12C and R184G). One core (core 0, G12D) also contained oncogenic *Kras* mutant reads at frequencies below the mutation caller threshold.

**Table 2.**
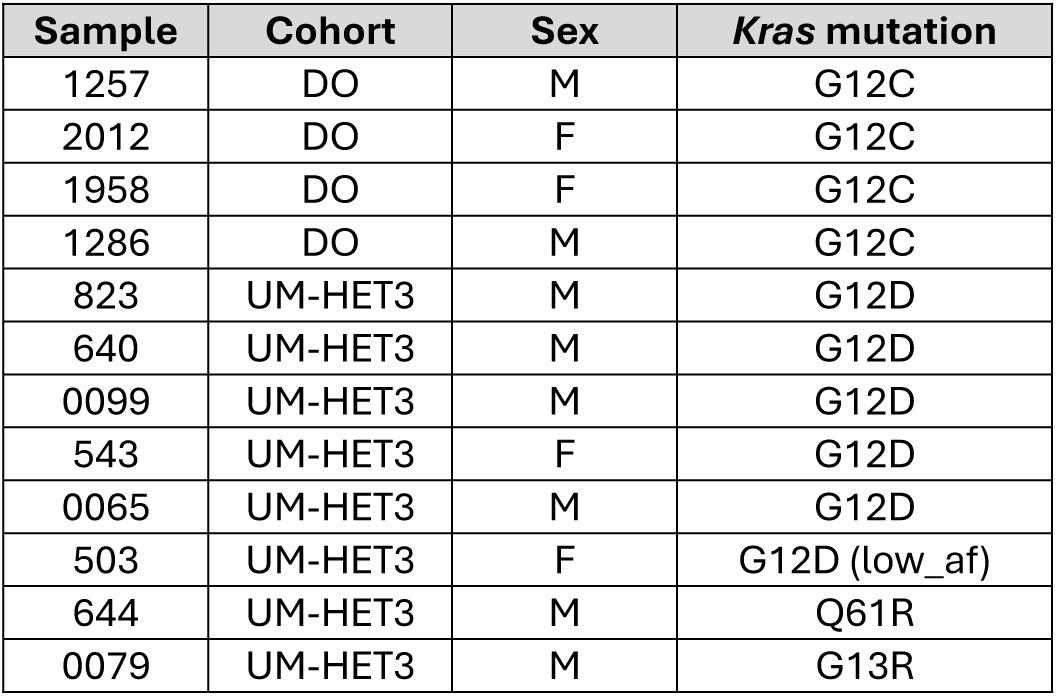
*Kras* mutations in mouse neoplasm samples.

Interestingly, somatic mutations differed in the two genetic backgrounds. The *Kras* p.G12C mutation was found only in tumors from DO mice. Tumors from UM-HET3 mice did not contain p.G12C, instead exhibiting a broader spectrum of *Kras* alterations, e.g. p.G12D, p.G13R, and p.Q61R. None of these 3 mutations were found in tumors from DO mice. In addition, one UM-HET3 tumor (core 11) carried the *Braf* c.1910T>A (p.V637E) mutation, the murine homolog of the well-known human *BRAF* V600E mutation. These mutations (*Kras* G12C, G12D, G13R and Q61R and *Braf* V637E) are all established oncogenic variants in ClinVar or CIViC (Methods; Table S2). We did not find any recurrent missense *Egfr* variants; the *Egfr* variants seen in multiple samples were mostly synonymous or intronic germline polymorphisms listed in dbSNP. *Trp53* mutations were rare, in contrast to the *Trp53* loss used in the KP model. Only two tumors, both from DO mice, carried *Trp53* missense variants not found in dbSNP at VAF above 0.1: c.808C>T (p.R270C; core 2), the murine homolog of the human *TP53* R273C hotspot, and c.1121C>T (p.T374I; core 1), which corresponds to human T377. In core 1, p.T374I was present at high allele frequency (VAF 0.95) but was not detected in core 4 from the same tissue block. Collectively, these findings indicate that UM-HET3 tumors harbor a diverse array of oncogenic variants, whereas DO tumors exhibit a more restricted mutational landscape, with a predominance, potentially exclusivity, of *Kras* p.G12C-driven tumorigenesis. Still, the small size of this lung cohort limits our ability to identify statistically significant associations between genetic background and drivers, suggesting the value of more extensive sample sets.

### Spontaneous *Kras* driver mutations occur at high allele frequency and are amplified after acquisition

*Kras* mutations mainly occurred at high allele frequencies (>0.4), with all 5 cores with p.G12D meeting this threshold and 5 of 6 samples with p.G12C also meeting this threshold (**Figure 2C**). This supports their driver status, consistent with human tumors (27% of The Cancer Genome Atlas, i.e. TCGA, human lung adenocarcinomas carry *KRAS* driver mutations, mostly at codon 12; **Figure S1A**). To exclude the possibility of germline *Kras* G12C/D mutations, we sequenced matched normal tail-tip tissue from the same animals at this locus (Methods), confirming that these mutations are absent in normal tissue. As noted above, we observed few *Trp53* mutations, as only one tumor showed an amino acid-changing *Trp53* mutation with allele frequency >0.4. Thus, spontaneous mouse lung tumors differ from the KP tumors often used in GEMM studies.

The targeted deep sequencing data also distinguished germline variants (**Figure S2**: *Kras*, **Figure S3**: *Egfr*, **Figure S4**: *Braf*, **Figure S5**: *Trp53*). For example, two detected *Kras* variants were present in the mouse dbSNP database. The variant *chr6:145246710:A>G* was found at VAF > 0.97 in every lung tumor core except core 2 (VAF 0.16), suggesting it is homozygous in most samples, while c*hr6:145234202:C>T* showed AF values typically close to 0.5, suggesting heterozygosity. The *chr6:145246710:A>G* variant is absent in C57BL/6J (the reference genome) but present in all remaining founder strains (3 UM-HET3 and 7 DO), while c*hr6:145234202:C>T* is present in 1 of the UM-HET3 founders and 4 of the DO founders (**Figure S6**). Interestingly, despite its lower prevalence in founder strains, the c*hr6:145234202:C>T* variant was also present in every core except core 2, at a variable range of VAFs. This suggests that neoplasms preferentially arise in mice heterozygous or homozygous for this variant. Comparison of somatic G12D/C and local germline variant allele frequencies provided evidence for recurrent copy-number gains at the *Kras* locus affecting the mutant allele (**Figure 2E**). These somatic and germline VAFs were positively correlated (R² = 0.66, p = 8×10⁻⁴), supporting their being affected by shared copy number events. Most G12D and G12C VAFs exceeded 0.5, which is possible only with copy number alterations. The germline VAFs likewise often exceeded 0.5 without being identically 1.0, supporting initial *Kras* G12C or G12D heterozygosity followed by allele-specific copy number amplification. This co-occurrence of *Kras* drivers with allele-specific germline variants suggests that cis-DNA interactions influence the allele on which *Kras* drivers arise.

### Tumors in genetically diverse mice share a similar early phenotypic state

To delineate the pathways and cellular states associated with these tumors, the tissue microarray (**Table S1**) was profiled using Xenium Prime 5K spatial transcriptomics. Control samples, consisting of one normal lung and one spleen tissue, were included for comparison. Following quality control and preprocessing, cells from all tumor cores, excluding the controls and the histiocytic sarcoma, were analyzed. Low-resolution Leiden clustering was used to identify shared cellular transcription patterns across samples (**Figure 3A**; Figure S7). This process yielded 8 major clusters.

**Figure 3:**
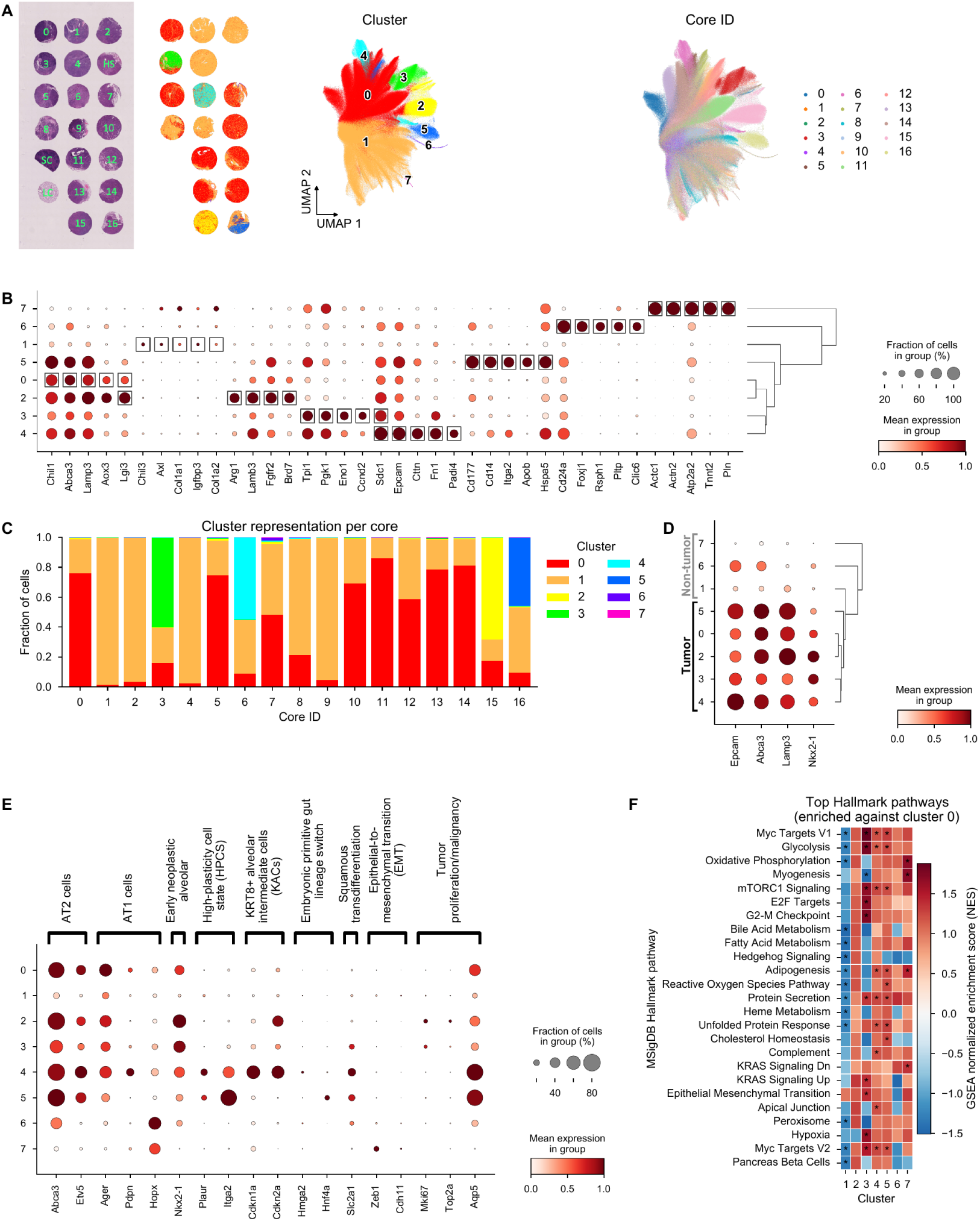
Spontaneous tumors exhibit recurrent cellular states. A) The TMA slide for a select cohort of lung adenocarcinoma samples showing side-by-side images of H&E and Xenium (color coded by Leiden clusters) (left), UMAP of the cells in the Xenium data colored by Leiden clusters (middle), and core of origin (right) B) Expression and abundance of differentially expressed genes across the Leiden clusters. The gray squares show the top-5 genes that most distinguish each cluster from the others. C) Abundance of clusters in each TMA core D) Expression of markers of lung adenocarcinoma in each cluster E) Expression of genes involved in lung adenocarcinoma progression in each cluster F) Hallmark gene set enrichment of differentially expressed genes between each cluster and cluster 0. * indicates significantly enriched pathways (Methods).

The genes distinguishing each cluster clarified whether each consisted mainly of tumor or non-tumor cells. **Figure 3B** shows the 5 genes for each cluster that are most disparate from the other clusters (boxed genes). Clusters 0 (red) and 1 (orange) were consistently observed in multiple cores ( **Figure 3C**), suggesting they are common early states (although ROI selection affects the proportions of clusters in a given sample). Cluster 0 exhibited expression patterns associated with tumor cells, while cluster 1 (identified initially as adenoma by pathologists from the H&E) exhibited weaker tumor expression patterns. Visual analysis of the cells in cluster 1 suggested it is a combination of non-tumor epithelial cells, macrophages, fibroblasts, and other immune populations, as supported by its distinguishing genes *Chil3, Axl, Col1a1, Igfbp3, and Col1a2.* Clusters 0, 2, 3, 4, and 5 exhibited elevated expression of *Epcam*, *Abca3*, *Lamp3*, and *Nkx2-1*, consistent with known lung cancer transcriptional profiles (**Figure 3D**). Clusters 1, 6, and 7 showed weaker expression of these genes suggesting they are primarily non-tumor, though cluster 6 did exhibit moderate expression of *Epcam* and *Abca3*. Based on their distinguishing genes, cluster 6 appears to be ciliated epithelium, and cluster 7 appears to be pulmonary-vein myocardium or airway smooth muscle cells. Overall, lung tumor cells (LTCs) in these samples exhibited a core phenotype characterized by robust and consistent expression of *Epcam, Chil1, Lamp3*, and *Abca3* (**Figure 3B** and **Figure S1B**). These markers distinguish LTCs from other epithelial and endothelial populations and demonstrate a conserved baseline transcriptional program across tumors. Interestingly, we observed that *Ager* is also high in cluster 0 and across the tumor clusters, potentially showing an AT2 to AT1 differentiation.

To further clarify these clusters, we analyzed their behavior with respect to known cell programs in lung cancer, i.e. AT2 cells, AT1 cells, early neoplastic alveolar cells, the high plasticity cell state ^15^, KRT8+ alveolar intermediate cells (KACs), the embryonic primitive gut lineage switch, squamous trans-differentiation, epithelial-to-mesenchymal transition (EMT), and tumor proliferation (**Figure 3E**). As expected, the non-tumor clusters (1, 6, 7) showed low AT2 activity. The high-plasticity *(Plaur, Itga2)* and proliferative tumor (*Aqp5*) programs were predominantly detected in clusters 4 and 5, and cluster 4 showed a strong KAC signature. Interestingly, no cluster showed strong expression of both EMT markers *Zeb1* and *Cdh11*, even though cluster 3 expresses the upstream EMT marker *Tpi1*. For each cluster, we further identified genes differentially expressed relative to cluster 0 and performed gene set enrichment analysis using MSigDB Hallmark pathways. Cluster 1 contrasted starkly with the other clusters (**Figure 3F**). Cluster 1 showed largely quiescent pathway activity, consistent with a lack of active tumor cells (Figure S7, core 8). Clusters 3, 4, and 5, by contrast, showed significant upregulation of pathways governing cell proliferation and metabolism, consistent with more malignant phenotypes.

### Recurrent cellular states exhibit differing malignancy

Partition-based Graph Abstraction (PAGA)^16^, an approach to estimate trajectories between cell populations based on single cell expression data, provided evidence that cluster 0 has a central role among the expression clusters (**Figure 4A**). Within the PAGA graph, for each of the tumor clusters 2, 3, 4, and 5, the cluster to which it is most connected is cluster 0. Cluster 1 is also more strongly connected to cluster 0 than to any other tumor cluster, and cluster 0 is connected to the non-tumor clusters 6 and 7 only via cluster 1. Diffusion pseudotime analysis rooted on cluster 0 placed clusters 4 and 5 furthest from it (**Figure 4B**). These findings support a model in which cluster 0 may emerge as an originating tumor hub from non-tumor cluster 1, then give rise to functionally and transcriptionally distinct tumor cell populations, i.e. clusters 2, 3, 4, and 5. Given the heterogeneity of cells within cluster 1, cluster 0 likely derives from the cluster 1 epithelial populations.

**Figure 4:**
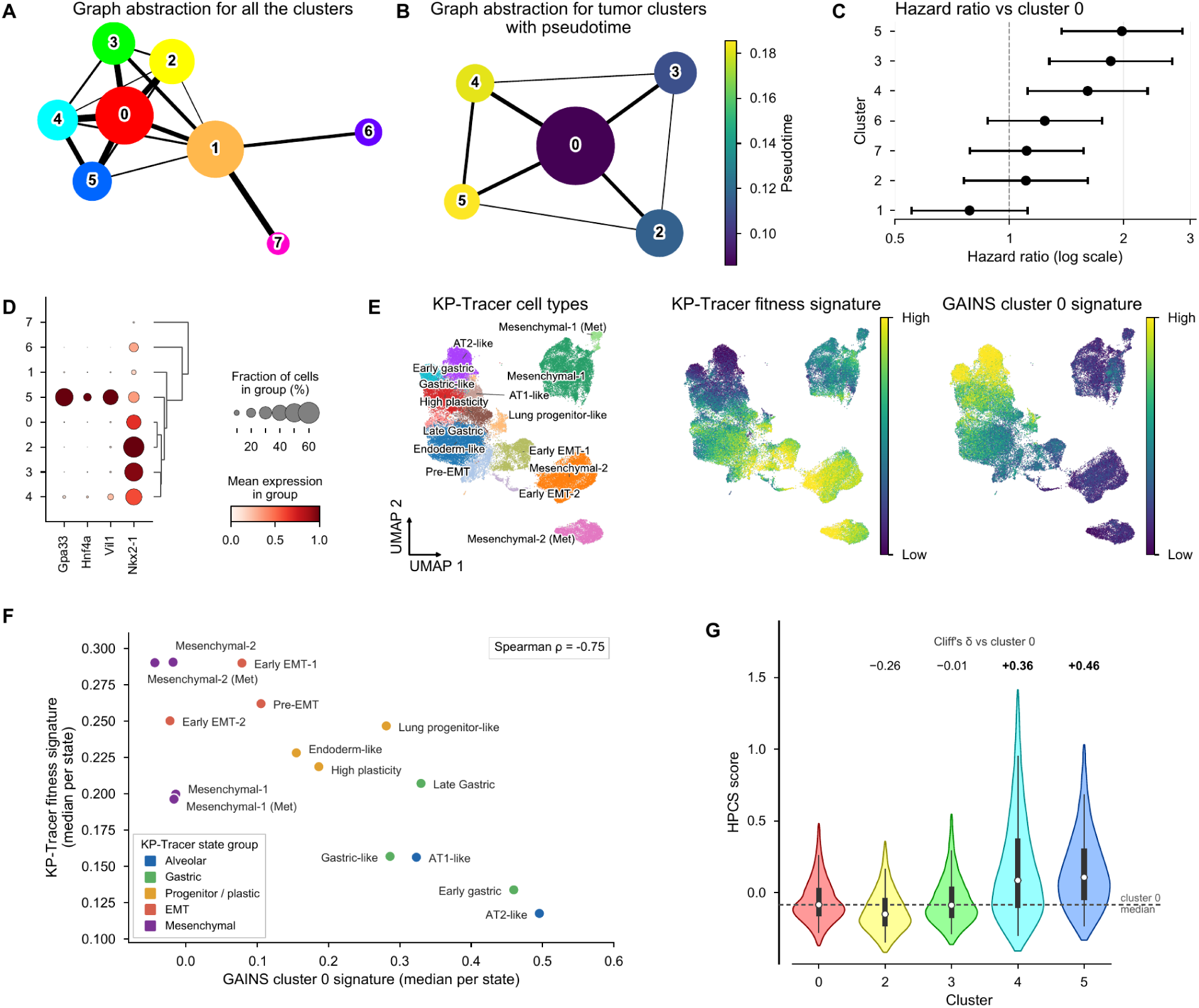
Recurrent cellular states exhibit differing patterns of malignancy. A) PAGA analysis plot showing the coarse-grained cellular similarity network, where each dot corresponds to a Leiden cluster with its size representing the number of cells and link width showing the strength of similarity. B) Diffusion pseudotime, rooted on cluster 0, overlaid on the PAGA graph of the tumor clusters C) Hazard ratios from Cox proportional hazards models of TCGA lung adenocarcinoma patients, based on expression similarity to each cluster (multivariable models adjusted for age, sex, and stage). D) Markers of gastric differentiation showing specificity in cluster 5 E) UMAP plots for KP-Tracer scRNAseq data showing cell types (left), fitness signature (middle) and the enrichment of top 50 differentially expressed genes from cluster 0 (right) F) Median KP-Tracer fitness signature score against median GAINS cluster 0 signature score, for each KP-Tracer cell state, colored by state group G) High plasticity cell state (HPCS) score across the clusters. Values above the violins are Cliff’s delta for the corresponding cluster versus cluster 0.

To evaluate whether the mouse tumor clusters recapitulate behaviors in human lung adenocarcinoma, we compared the mouse cluster expression to bulk RNA expression from human TCGA LUADs. Mouse Xenium transcriptomic data were aggregated into pseudo-bulk profiles for each cluster and compared against patient tumors. Even after adjusting for age at diagnosis, sex, and tumor stage in a multivariable Cox proportional hazards model, high cluster 5 enrichment was independently associated with decreased overall survival (**Figure 4C**). Enrichment of each of the three malignant clusters (3, 4, 5) was associated with worse overall survival in TCGA patients (cluster 3: p-adj=0.004, cluster 4: p-adj=0.02, cluster 5: p-adj=0.002). Enrichment of clusters 1, 2, 6, and 7 was not associated with significant differences in outcome (p-adj > 0.3). These findings suggest that tumor expression states identified in murine models correspond to clinically relevant phenotypes in human lung adenocarcinoma.

While the three malignant clusters are each predominantly in a single core (cluster 3 in core 3 and cluster 5 in core 16, both from UM-HET3 mice, and cluster 4 in core 6 from a DO mouse; **Figure 3C**), they exhibit behaviors associated with known deleterious human LUAD states. For example, cluster 5 displayed a profile consistent with the known human lung cancer phenotype of gastric or mucinous differentiation^17^, including increased expression of *Gpa33*, *Hnf4a*, and *Vil1* and lower expression of the canonical lung lineage transcription factor *Nkx2-1* (**Figure 4D**). Pathologist review of the cluster 5 H&E (core 16; Figure S7) identified disorganized cords with anisocytosis and anisokaryosis, features of malignancy. Cluster 3 exhibited expression features consistent with EMT, notably with elevated expression of *Tpi1* (**Figure 3B**).

Our clusters showed overlap with biomarkers of intratumoral fitness identified in prior studies. We compared our clusters to fitness biomarkers from the KP-Tracer study^18^, which estimated fitness in KP LUAD GEMM models through continuous lineage tracing. Specifically, we defined a score based on genes highly expressed in cluster 0 (Methods). Analysis of this score in KP-Tracer scRNAseq data showed that cluster 0 is consistent with early events in the KP model (**Figure 4E, F**). Furthermore, we compared our expression clusters with the high-plasticity cell state (HPCS) from Chan 2026^15^. Clusters 4 and 5 exhibited elevated expression of cellular plasticity markers (**Figure 4G**), consistent with their emergence as more advanced and adaptive tumor phenotypes from the initial cluster 0 state.

### Spatial relationships among cellular states

We hypothesized that the evolution of cluster 0 into more malignant clusters would be reflected in spatial proximity of cells that evolve into one another. Supporting this interpretation, cluster 0 was frequently observed in close spatial proximity to the malignant clusters. Examples of co-localization of cells of cluster 0 with cells of the malignant clusters are shown in **Figure 5A** (cores 3 and 16). Cells from these malignant states are often also strongly localized, suggesting that local proliferation occurs after emergence from cluster 0. Similarly, an example of co-localization of cluster 0 and cluster 1 is shown in **Figure 5A** (core 8), supporting the derivation of cluster 0 from cluster 1. These qualitative proximity relationships are consistent with the tumor progression framework described in **Figure 4B**. Core 8 also contains cells (light blue) that appear to have recently progressed into cluster 4.

**Figure 5:**
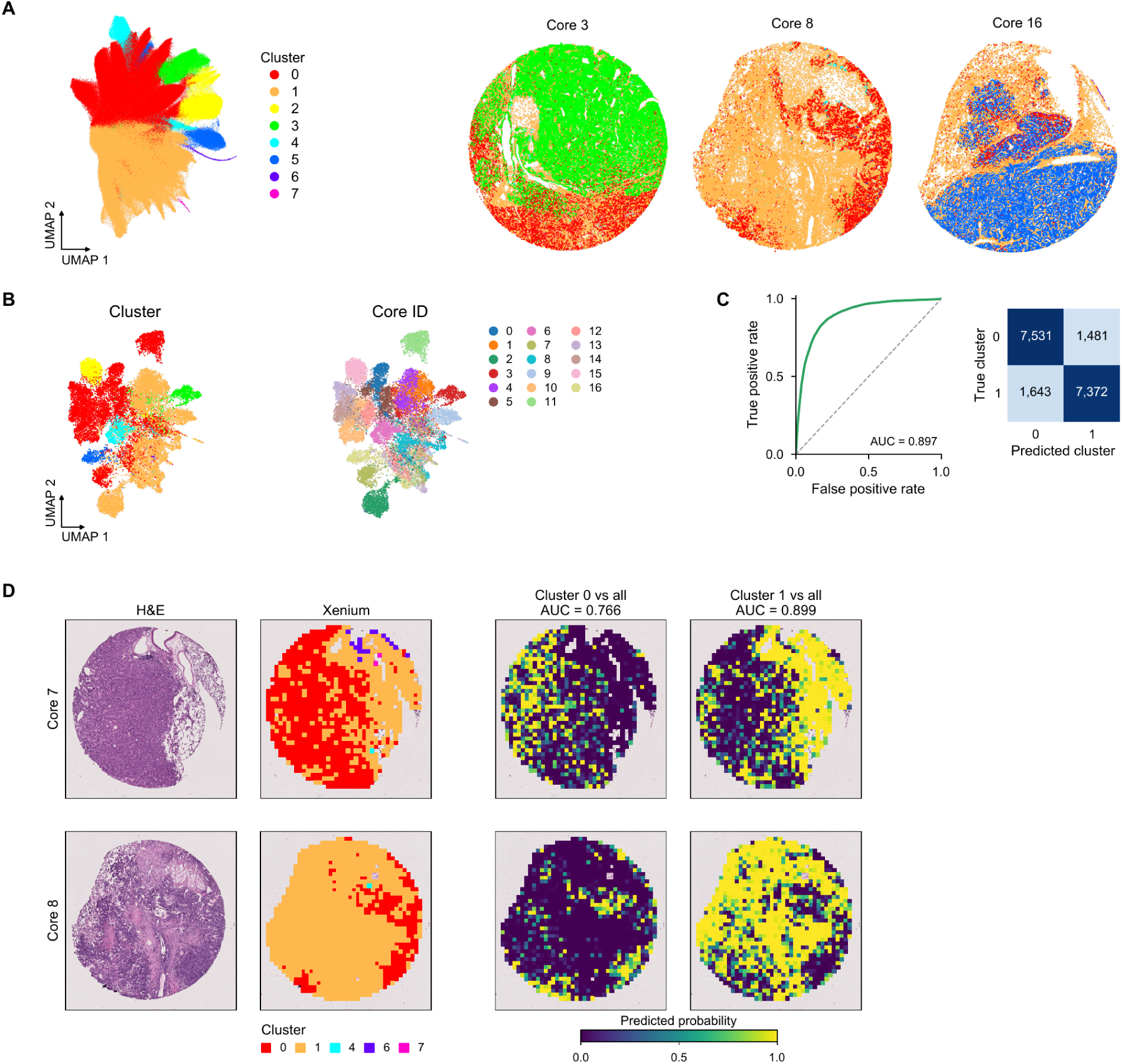
Spatial relationships among cellular states. A) Example of cores bifurcated by two clusters. UMAP of the Xenium cells colored by Leiden cluster (left), with cores 3, 8, and 16 (left to right) also colored by cluster. B) UMAP of foundation model (UNI2) embeddings of the TMA histology image tiles, color coded by the dominant Xenium cluster of each tile (left) and the core ID (right). C) TMA histology classification ROC curve (left) and confusion matrix (right) for the task of predicting cluster 0 versus cluster 1 (threshold 0.5). D) Example cores with H&E and Xenium cluster coloring, alongside the predicted probabilities of cluster 0 and cluster 1 relative to all other clusters

The spatial co-occurrence of cells from cluster 1 and cluster 0 suggests the importance of understanding this non-tumor to tumor transition, and it would also be valuable to identify such spatial transitions in datasets lacking spatial transcriptomics. We therefore investigated whether expression clusters can be distinguished from H&E images. To do this, we divided each H&E image into tiles and computed UNI2 H&E foundation model embeddings^19^, annotating each tile by the dominant cluster in the co-registered Xenium data (Methods). Expression clusters were largely disjoint in the corresponding H&E UMAP (**Figure 5B**). We did observe more overlap between clusters 0 and 1, as would be expected from the evolution of cluster 0 from cluster 1. A minority of cluster 0 and cluster 1 regions overlapped with malignant clusters. Thus, H&E images qualitatively support the cluster progression framework inferred from Xenium data.

To better quantify these observations, we tested whether H&E-based classifiers could be trained to distinguish Xenium clusters. A logistic regression model based on H&E tile embeddings was trained with cross-validation (Methods). We focused on distinguishing cluster 0 from the others, given its importance as the earliest tumor state. Classification of cluster 0 against all others showed good accuracy (AUC=0.766 with 95% CI: 0.760–0.772). Distinction of cluster 0 from cluster 1 showed increased accuracy (AUC=0.897 with 95% CI: 0.892–0.901) (**Figure 5C**). We also observed clear separation of cluster 1 vs. the rest of the clusters (AUC=0.899 with 95% CI: 0.895–0.903). Example cores with per-tile predicted probabilities for both tasks are shown in **Figure 5D**. These findings indicate that the tumorigenic cluster 1 to cluster 0 transition is accompanied by changes quantifiable in H&E images.

## DISCUSSION

In this study, we conducted a comprehensive analysis of spontaneously arising tumors in aged, genetically diverse mouse populations. While GEMMs, such as the KP model, provide controlled systems for investigating tumor initiation and progression, spontaneous tumors in aged mice more closely capture early-stage tumorigenesis under conditions similar to those in which human cancers develop. While others have previously described the presence of tumors in aged mice, we characterize these tumors molecularly, showing that they have the potential to progress beyond benign lesions to highly plastic states. These spontaneous tumors are also amenable to the investigation of genetic background-dependent effects.

We have found that spontaneous tumors are common in many aged mouse organs, and as a proof of principle we focused here on lung cancer. In patients, the lung is also an organ to which tumors commonly metastasize. The tumors studied here are primary lung adenocarcinomas, as evidenced by their expression of canonical AT2 markers such as *Abca3*, *Lamp3*, and *Nkx2-1*. Therefore, the behaviors we describe here are distinct from metastatic considerations.

Our results show the influence of genetic background on somatic driver selection. Previous accounts have indicated that BALB/c mice exposed to carcinogens preferentially develop tumors with *Kras* p.G12D mutations, whereas A/J mice preferentially develop *Kras* p.G12C mutations^20^. Consistent with these observations, in our study *Kras* p.G12C occurred only in DO mice, for which A/J is a founder strain. *Kras* p.G12D occurred only in UM-HET3 mice, which have BALB/c ancestry. UM-HET3 tumors also showed *Kras* p.G13R, p.Q61R variants, and *Braf* p.V637E, the murine ortholog of human *BRAF* V600E. These associations suggest that background-dependent driver selection can persist in genetically heterogeneous populations. While our current cohort sizes lack power to identify individual candidate genes driving tumor incidence and subtype, we expect that our efforts to increase cohort sizes will improve such mapping in the future.

The substantial fraction of aged mice containing spontaneous tumors indicates that they can be used for evaluating the efficacy of therapies in the context of age. Currently this is limited by the incidence rate, but this process will become more efficient if spontaneous rates can be increased via elucidation of germline dependence. Several of the variants we identified, including *Kras* G12C and G12D and *Braf* V637E, already correspond to alleles under active therapeutic targeting in human cancer in multiple organ types, e.g. via allele-specific inhibitors targeting *KRAS* and *BRAF* mutations^21–24^. Additionally, we believe that these types of datasets will be important for modeling the progression of human cancers with aging. The datasets of spontaneous tumors here share common genetic drivers with those found in human lung adenocarcinoma, providing “ground-truth” datasets that may aid in the training of cross-species foundation models to model aging and cancer risks in humans. Beyond lung, the resources from the GAINS collection are likely to be informative for other questions: neoplasms from other organs and their scanned H&E slides for comparative pathology and the training of image-based models, Giemsa-stained blood smears for age-related hematology, and fecal samples for microbiome studies. Because all of these come from the same genetically diverse aged animals, these findings can be linked across tissues.

A related observation that mouse tumor driver mutation frequencies are shaped by genetic background was recently made by Aitken et al.^25^, who used a single dose of the mutagen diethylnitrosamine at 15 days of age to induce liver tumors in four inbred strains. There are notable differences from our study, which takes a broader approach. First, our tumors arose spontaneously in 24-month-old animals rather than after acute mutagen exposure in early life, so the driver biases we observe are less likely to reflect the mutational spectrum or repair dynamics of a single carcinogen. The drivers we found are also canonical human LUAD hotspots (*Kras* G12C, G12D, G13R and Q61R, and *Braf* V637E), and they arose in the aged tissue context in which human lung cancer typically develops. Second, DO and UM-HET3 mice are outbred, so each animal carries a unique, heterozygous combination of known founder haplotypes, whereas inbred strains offer only fixed homozygous genotypes. This genetic diversity makes it possible in principle to map the germline variants responsible for tumor phenotype, e.g. we observed that somatic *Kras* mutations arose preferentially on specific alleles, consistent with *cis* interactions between germline and somatic variation. Third, GAINS spans both sexes and all major organs, providing opportunities to distinguish a much wider array of population- and sex-specific differences in tumor incidence.

Within these tumors, we observed common spatial behaviors, notably the prevalence of a pre-tumorous cluster (cluster 1) that appears to give rise to an early tumor state (cluster 0) that was detectable in all samples. These classifications were occasionally discordant with pathologist H&E evaluations, which is perhaps not surprising given the finer spatial resolution of Xenium analysis compared to manual whole slide evaluations. On the other hand, some samples annotated as adenocarcinoma by the pathologist (e.g. core ID 1=mouse sample 1958, *Kras* G12C) showed driver mutations even though the sample was made up largely of cluster 1 (**Figure 3C**). These findings suggest that finer subclustering, both via expression analysis and H&E-based deep-learning analysis, will be valuable for understanding tumor initiation. This is in addition to decomposition analyses needed to understand the role of immune and stromal populations, which are a key topic but which we have skipped here for coherence (see Limitations). In addition to these early tumor processes, we identified locally proliferating malignant states that emerge from cluster 0 and that share properties predictive of outcome in human LUAD patients. It is also possible that there may be tumor cells within cluster 1 that have a distinct cell of origin from cluster 0.

Jones et al.^26^ recently reported on spatiotemporal profiling of the KP mouse model, identifying spatial communities associated with progression and hypoxia. They also observed local growth of subclones, though their work presents more variegated spatial examples and focuses on late-stage processes such as growth-induced hypoxia and downstream stromal/tumor interactions. Our system, in contrast, shows commonalities across samples related to early expression behaviors, i.e. the prevalence of early states cluster 1 and cluster 0, contrasted by rare divergence events in which highly malignant clusters emerge and proliferate. These qualitative differences are likely because Jones et al.^26^ initiate tumors into a malignant *Kras* G12D-upregulated / p53-deficient state followed by 12-16 weeks of growth before profiling, while our initiation-free spontaneous tumor approach yields tumors at earlier stages and with a broader range of naturally occurring drivers. The role that aging plays in tumor formation remains to be elucidated. Epithelial inflammation associated with aging may contribute to a higher risk of malignant transformation, but more work is needed to test this.

Finally, a caveat of this study is that our inference of the timing of events derives largely from the recurrence of driver mutations and expression clusters, which appear robustly despite variations in genetic backgrounds and individual tissues. Additional important temporal events may remain to be resolved, which may be addressable through larger sample sizes, altered timing of aged mouse collection, and improved DNA and RNA profiling. Our current data suggest that early selection pressures involve genes such as *Chil1* and background-dependent *Kras* mutations, while the high-plasticity and gastric/mucinous states mark later, more malignant clusters. Mutations in genes such as *Stk11*, *Cdkn2a*, and *Keap1*, which are frequently altered in *Kras*-mutant cancers^27^, should be investigated in future studies. Further transcriptional and DNA profiling will provide opportunities to identify the early events in spontaneous tumors and resolve how genetic background shapes their evolution in genetically heterogeneous, naturally aging populations.

### Limitations of the study

A key methodological constraint is the small number of sequenced samples (18 samples from 12 UM-HET3 and 4 DO mice). This limits the statistical power to draw conclusions about mutational frequencies and distribution patterns. The sequencing panel was restricted to only four oncogenic drivers (*Egfr*, *Kras*, *Braf*, and *Trp53*), so mutations in other clinically relevant genes, such as *Stk11*, *Cdkn2a*, and *Keap1*, are unknown. The use of FFPE tissue and small sample size also created technical difficulties in extracting sufficient high-quality DNA, which limited the panel size.

On the transcriptomic side, the Xenium Prime spatial platform (∼5000 genes) does not capture the full complexity of tumor cells or their microenvironment. This may have caused the study to miss cell states or signaling pathways, or expression markers of tumor heterogeneity.

A broader limitation concerns the translational assumptions underlying cross-species expression and mutational comparisons with the human TCGA LUAD cohort. Although correlations in transcriptional programs are observed, functional equivalence between mouse and human tumors cannot be directly confirmed, given differences in immune context, microenvironment, and species-specific gene regulation. Relatedly, while spontaneous mouse models better recapitulate natural tumor evolution than engineered ones, the compressed developmental timescale in mice may not fully mirror the decades-long sequential accumulation of mutations seen in human cancers.

This study has focused on tumor cell behaviors but not immune infiltration, due to the strong consistency of tumor cell intrinsic behaviors across samples. Analysis of the immune tumor microenvironment, while important (e.g. we observe lymphoid aggregates in multiple samples), is more suited to a separate, rather than integrated, quantification approach because of the differences in cell type prevalence and scope of expression heterogeneity in immune populations relative to tumor populations.

Finally, the characterization of germline susceptibility variants, which may predispose individuals to tumor initiation or influence subtype specificity, remains incomplete. Together, these limitations highlight important directions for future investigation while contextualizing the conclusions of the current study.

## RESOURCE AVAILABILITY

### Lead contact

Further information and requests for resources and reagents should be directed to and will be fulfilled by the lead contact, Ron Korstanje.

### Materials availability

Additional information about the GAINS resource is available at https://www.jax.org/research-and-faculty/resources/genetic-and-aging-influences-on-neoplastic-susceptibility. Samples are available to researchers upon request; FFPE tissue, blood smears and fecal samples are finite, so requests are fulfilled as material allows.

### Data and code availability

- Targeted amplicon sequencing and Xenium spatial transcriptomics data have been deposited at the NCBI Sequence Read Archive and the Gene Expression Omnibus; accession numbers will be provided and the data made publicly available upon publication.
- Processed data and all original code that regenerates the figures, tables and reported numbers have been deposited at Zenodo (https://doi.org/10.5281/zenodo.24406074) and will be publicly available upon publication.
- Any additional information required to reanalyze the data reported in this paper is available from the lead contact upon request.

## ACKNOWLEDGEMENTS

We gratefully acknowledge the contribution of the Histopathology Sciences, the Single Cell Biology Laboratory, the Genome Technologies Service, and Data Science at The Jackson Laboratory for expert assistance with the work described in this publication. Work was supported by NCI Cancer Center Support Grant P30CA034196, the Jackson Laboratory Director’s Innovation Fund, The Jackson Laboratory Shock Center of Excellence in the Basic Biology of Aging (P30AG038070), and The Jackson Laboratory Interventions Testing Program (U01AG022308).

## AUTHOR CONTRIBUTIONS

**Adam Thiesen** led the spatial data planning and data generation, analyzed all data, and wrote the manuscript.

**Javad Noorbakhsh** analyzed all data and wrote the manuscript.

**Sema Akkurt** analyzed the spatial data and performed comparisons to human datasets.

**Ardian Ferraj** analyzed Ampliseq data and supported spatial analysis.

**Kevin Koegel** managed all sample logistics and data and created the GAINS webpages.

**Alicia Warren** maintained the mice and performed the sample collections.

**Peter Reifsnyder** maintained the mice and performed the sample collections.

**Susan Sheehan** coordinated mouse logistics and sample collections.

**Jessica Wong** performed histopathological evaluation of mouse H&E samples and spatial omic samples.

**Todd Sheridan** performed histopathological evaluation of H&E samples and spatial omic samples, including evaluations based on clinical pathology standards.

**Emily L. Jocoy** coordinated sample embedding into tissue microarrays, tissue quality control, and spatial data acquisition.

**Te-Chia Wu** contributed to sample preparation and comparison to human datasets.

**Paul Robson** contributed to project development and spatial data acquisition.

**A. Phillip West** contributed to project development and spatial data interpretation.

**Olga Anczukow** contributed to project development and spatial data interpretation.

**Katerina Politi** contributed to project development and spatial data interpretation.

**Karolina Palucka** led project design, spatial data interpretation, and contributed to writing the manuscript.

**Jeffrey Chuang** led project design, planned spatial data generation and analysis, and wrote the manuscript.

**Ron Korstanje** conceived the original idea, led project design, planned mouse aging and necropsy activities, analyzed data, and wrote the manuscript.

## DECLARATION OF INTERESTS

Katerina Politi reports funding to the institution from AstraZeneca and Roche/Genentech, and consulting fees from AstraZeneca, BMS, J&J and Revelio Therapeutics, Inc. K.Pol. is a co-inventor on a patent related to *EGFR* T790M mutation testing, with royalties paid from MSKCC/MolecularMD. K.Pol. is a co-founder of and consultant for Revelio Therapeutics, Inc.

A.P.W. is the principal investigator on a sponsored research agreement with Neolaia Bio administered through The Jackson Laboratory. The sponsor had no role in the study design, data collection, analysis, decision to publish, or preparation of this manuscript, and the funded research is unrelated to the subject matter of this work.

## DECLARATION OF GENERATIVE AI AND AI-ASSISTED TECHNOLOGIES IN THE MANUSCRIPT PREPARATION PROCESS

During the preparation of this work, the authors used Claude Code (Anthropic; Claude Opus models) as an assistant for editing the text, checking reported numbers against the underlying data, and writing code for figure generation; every figure panel is computed by this code directly from the data. The tool was used iteratively under the authors’ direction: each proposed edit or analysis was reviewed by the authors before being accepted, revised or rejected, and all changes to the manuscript were recorded as tracked changes. The pathology foundation model UNI2-h (Mahmood Lab, Harvard Medical School and Brigham and Women’s Hospital) was used as part of the research methods to embed H&E image tiles, as described in the Methods. The authors take full responsibility for the content of the published article.

## METHODS

### Mouse populations

#### UM-HET3

The genetically diverse UM-HET3 population is a four-way cross between Balb/cByJ, C57BL/6J, C3H/HeJ, and DBA/2J, where female offspring from the cross between Balb females and C57BL/6J males are mated with males from the cross between C3H females and DBA/2J males. In this population, no two UM-HET3 mice are identical, but each mouse shares half of its genome with every other mouse in the population. This heterogeneous cross has been well characterized in aging studies and is used by the NIA’s Interventions Testing Program^13^.

#### Diversity Outbred (DO)

The genetically diverse DO population was generated by mixing the genomes of eight founder strains (129S1, A/J, C57BL/6J, NOD, NZO, CAST, PWK, WSB) that were selected from three different mouse subspecies to create maximum genetic diversity. This population has been randomly bred for many generations, increasing recombination rates with each generation. For this study we used mice from generations G33, 35, 37, 39, 41, 42, 43, and 44.

All animal experiments were performed in accordance with institutional guidelines and principles in the Guide for the Care and Use of Laboratory Animals (National Academies Press, 2011), were approved by The Jackson Laboratory’s Institutional Animal Care and Use Committee, and were conducted in AAALAC-accredited facilities.

### Husbandry

Animals were maintained on a rodent chow diet (LabDiet 5KOG, St. Louis, MO, USA) in specific-pathogen-free rooms (D1 and B7) monitored by The Jackson Laboratory’s animal health program (room health reports: https://www.jax.org/jax-mice-and-services/find-mice/why-jax-mice/animal-health-program/animal-health-reports), at a temperature between 20 - 22°C, humidity between 38 and 42%, and a 12-hour light:dark cycle.

### Necropsies, histopathology, and tissue microarray generation

Animals were euthanized at 24 months of age via CO2 asphyxiation, and a complete necropsy was performed where any suspected neoplasm was collected, fixed in 10% neutral buffered formalin for 24 hours, and paraffin embedded under RNase-free conditions. Paraffin blocks were stored at 4°C. Lesions of the lung, liver, lacrimal gland and male reproductive organs were examined microscopically; lesions at other sites were recorded at gross necropsy. Collected lung tissues were sectioned at ∼5 µm, hematoxylin and eosin (H&E) stained, and scanned using a 40x objective with a Hamamatsu NanoZoomer 2.0HT digital slide scanner. The whole slide imaging (WSI) dataset was evaluated by an ACVP board-certified pathologist (JW) and diagnosed using terminology consistent with the International Harmonization of Nomenclature and Diagnostic Criteria for Lesions in Rats and Mice^28^. In a subset of WSIs with tumors, regions of interest (ROIs) were selected as 2 mm diameter areas at the junction of tumors and normal tissue or at the junction of tumor areas with morphologically distinct cell populations. ROIs were annotated using QuPath^29^.

Lung neoplasm H&Es were assessed histologically by a mouse pathologist and annotated as adenoma, adenocarcinoma, histiocytic sarcoma, and metastatic lymphoma. H&Es were also evaluated by a human clinical pathologist, yielding similar categorizations. Adenocarcinomas were further stained with *Epcam* antibody to provide additional evidence for their epithelial nature. Based on pathologist H&E evaluations, we considered 14 presumed adenocarcinomas for ROI selection, emphasizing regions at the tumor-stromal boundary, and 3 presumed lung adenoma ROIs (2 of which also included some adenocarcinoma). In addition, we included 1 histiocytic sarcoma ROI, 1 normal lung, and 1 normal spleen on the TMA as comparisons to verify that Xenium data could be robustly obtained for different tissue types. However, interpretive analysis focused on the adenoma and adenocarcinomas, since the 3 comparative samples yielded outlier expression behavior compared to the neoplasms.

### TCGA mutation abundance

TCGA lung adenocarcinoma samples (Lung Adenocarcinoma, TCGA GDC 2025; 557 patients) were selected from cBioPortal^30^ (accessed November 2026) and mutations were limited to *KRAS* and *TP53* (Figure S1A).

### H&E analysis

The TMA whole-slide H&E image was registered to Xenium coordinate space using a custom pipeline and tessellated into non-overlapping 224×224 px tiles (56 µm at 0.25 µm/px). Tiles overlapping at least one Xenium-profiled cell and retaining ≥5 cells were kept, yielding 21,417 trainable tiles, each assigned to its dominant Xenium cluster by constituent cell count. A binary tile-level classification task was defined using Xenium-derived cluster labels as ground truth, distinguishing cluster 0 (the most prevalent, early-tumor-state cluster across cores) as the negative class from all other clusters (clusters 1–7) as the positive class. Tiles were embedded using UNI2-h^19^ into 1,536-dimensional vectors, which served as input to a linear logistic regression classifier, with loss weighted inversely to class frequency to correct for imbalance. Cross-validation was performed at the whole-TMA-core level using a stratified group k-fold scheme, ensuring tiles from the same core never appeared in both training and test sets^31^. The same procedure was used to distinguish cluster 0 from cluster 1 and cluster 1 from all other clusters. AUCs were then reported, with confidence intervals calculated using non-parametric bootstrapping with 1000 replicates.

### Somatic mutation profiling

Genomic DNA was extracted from 18 formalin-fixed, paraffin-embedded (FFPE) mouse lung tumor sections using the AmpliSeq for Illumina Direct FFPE DNA Kit (Illumina, Cat# 20023378). Targeted amplicon sequencing libraries were generated using a custom AmpliSeq panel (mm10 reference genome) designed to cover four genes of interest (*Braf*, *Kras*, *Egfr*, and *Trp53*) comprising 186 amplicons across 66 exons. The panel achieved an overall design coverage of 99.6%; per-gene coverage was 98.8% for *Braf*, and 100% for *Kras*, *Egfr*, and *Trp53*, with the first six codons of *Braf* exon 1 uncoverable due to repetitive sequence. Libraries were prepared using the AmpliSeq Library PLUS Kit (Cat# 20019101) with the AmpliSeq CD Index Set A (Cat# 20019105) for sample barcoding, followed by library normalization using the AmpliSeq Library Equalizer Kit (Cat# 20019171). Pooled libraries were sequenced on an Illumina NextSeq 2000 instrument using a P1 flow cell with a 300-cycle run, targeting a minimum sequencing depth of 2,000× per amplicon.

To confirm that the *Kras* G12C and G12D mutations identified in tumor tissue were somatic rather than germline in origin, primers flanking exon 2 of *Kras* were designed and used to amplify this region from genomic DNA isolated from tail-tip tissue of the same mice, followed by Sanger sequencing. Genomic DNA was isolated from tail-tip tissue using the NucleoMag Tissue Kit (Macherey-Nagel) according to the manufacturer’s protocol. DNA concentration and quality were assessed using the Qubit dsDNA BR Assay (Thermo Fisher Scientific), the NanoDrop 8000 spectrophotometer (Thermo Fisher Scientific), and the Genomic DNA ScreenTape Assay (Agilent Technologies).

### Amplicon sequencing variant calling

Targeted amplicon sequencing reads were processed using the Illumina DRAGEN^32^ Amplicon pipeline (v4.4.6) on the Illumina Connected Analytics cloud platform, aligned to the mouse reference genome (mm10), with variant calling restricted to amplicon target regions in tumor-only mode. Variants were filtered using DRAGEN’s built-in hard-filtering criteria, and only PASS variants were retained for downstream analysis. Functional annotation was performed using Ensembl VEP ^33^ (v115.2, GRCm38.p6, GENCODE M25). Germline variations were identified using the dbSNP annotations produced by the tool.

### Determining the clinical relevance of the variants

Mouse missense variants in *Braf*, *Egfr*, *Kras* and *Trp53* were validated against Ensembl GRCm39 (mm39) canonical translations, and their protein positions were mapped to genomic coordinates to enumerate all single-nucleotide changes encoding the observed amino-acid substitution. Each mouse protein was globally aligned to its human counterpart (*BRAF*, *EGFR*, *KRAS*, *TP53*; BLOSUM62, gap open −10, extension −0.5) to define the human-equivalent residue, and local conservation was calculated as residue identity within ±5 amino acids. The human residue was classified as a hotspot if it is listed in cancerhotspots.org (release v3)^34–36^. For conserved residues, the human codon was mapped to GRCh38 and candidate SNVs were queried in ClinVar^37^ and CIViC^38^ (accepted evidence items supporting the matching amino-acid change). Variants were classified using lung-specific evidence only (small-cell lung cancer excluded). Allele origin (germline, somatic or both) was obtained from CIViC variant origin and ClinVar submissions.

### Founder strain *Kras* variant analysis

Genome sequence and gene annotation for eleven strains were obtained from Ensembl, using the latest available assembly for each strain built on the GRCm39 mouse reference. These comprised the eight Diversity Outbred founders, C57BL/6J, A/J, 129S1/SvImJ, NOD/ShiLtJ, NZO/HlLtJ, CAST/EiJ, PWK/PhJ, and WSB/EiJ, together with the three additional UM-HET3 strains, BALB/cJ (the closest available assembly to the BALB/cByJ founder), C3H/HeJ, and DBA/2J, with C57BL/6J common to both groups. For each strain, the genome sequence was indexed with samtools, and the full genomic interval of the *Kras* gene, including introns, was extracted using each strain’s own annotation and oriented to match the sense of the gene, with orientation confirmed by matching the annotated start codon. Two candidate *Kras* variant positions were then evaluated across all eleven strains by pairwise alignment of each strain’s extracted *Kras* sequence to the C57BL/6J reference sequence using BLASTn, with the base present at each candidate position read directly from the resulting alignment for every strain, rather than inferred by projecting a fixed positional offset between genome assembly versions. All alignment segments, not only the top scoring one, were examined for coverage of each candidate position, and alignment orientation was independently verified for each strain prior to genotype assignment.

### Xenium data analysis

The FFPE TMA section was profiled on a Xenium Analyzer (10x Genomics; software 3.3.0.1) with the Xenium Mouse 5K Pan Tissue & Pathways Panel (5,006 genes). Cells were segmented using the Xenium Multi-Tissue Stain. After the run, the same section was H&E stained and scanned.

Single-cell transcript counts were extracted from Xenium spatial transcriptomics data, with each segmented cell treated as an individual observation. Following standard quality control and normalization, cells were clustered using the Leiden algorithm^39^, and differential gene expression analysis was performed to identify cluster-specific marker genes. Trajectory inference was carried out using partition-based graph abstraction (PAGA), followed by diffusion pseudotime (DPT)^40^ calculation, with the root cell in cluster 0, to order cells along inferred developmental or progression trajectories. All analyses were performed using the Scanpy package^41^.

For Figure S7, the H&E image of the Xenium section, stained after the Xenium run, was registered to the Xenium coordinates with an affine transformation fitted on the TMA core centers. The alignment was refined for each core by phase correlation of the hematoxylin signal with the Xenium cell density, and within each magnified region with the Xenium nucleus outlines.

### Re-analysis of Published Datasets

#### KP-Tracer

Processed expression data (adata_processed.nt.h5ad) were obtained from the original publication^18^. A "fitness signature" was defined using genes annotated as "Fitness Majority Vote Up – KP." An enrichment score for cluster 0 was calculated using the top 50 differentially expressed genes in that cluster relative to all other clusters. For Figure 4F, the cluster 0 and fitness scores were summarized as the median over the cells of each KP-Tracer cell state.

#### Chan et al. 2026

A high-plasticity cell state (HPCS) gene signature was defined using the top 100 genes from the "HPCS" column of the "Cell State Signature" table provided in the original publication^15^. Differences from cluster 0 were summarized with Cliff’s delta, the probability that a cell of the cluster scores higher than a cell of cluster 0 minus the probability that it scores lower, computed from the Mann–Whitney U statistic.

#### TCGA LUAD RNA analysis

TCGA LUAD RNA-seq was downloaded from the PanCanAtlas^42^ alongside the clinical data. The expression data were log2-transformed, and Entrez IDs were mapped to gene symbols with the Bioconductor annotation package org.Hs.eg.db^43^. Mouse tumor-cluster marker genes (top 500 DE genes per cluster) were mapped to human orthologs, and for each TCGA sample a cluster-specific score was computed as the mean expression of intersecting marker genes, reflecting the relative enrichment of each mouse-derived cluster. Patients were stratified into high- and low-enrichment groups for each cluster score (normalized to the reference cluster 0) and thresholded at the median ± 0.5×MAD, enabling assessment of the prognostic significance of these transcriptional programs. Multivariable Cox proportional-hazards models, adjusted for age, sex, and stage, were used to estimate hazard ratios for overall survival, with FDR correction across clusters.

### Hallmarks gene set enrichment

Gene set enrichment was done by identifying differentially expressed genes from each Leiden cluster against cluster 0. Gene set enrichment analysis (GSEA) was conducted on each cluster separately using the ‘MSigDB Hallmark 2020’ gene set^44^. Significantly enriched pathways were defined as those with FDR<0.2. For each cluster, a maximum of 5 significant pathways were selected for the final report.

### Figure generation

Figure panels were produced by Python scripts (matplotlib and seaborn) that compute each panel directly from the processed data. The scripts were written with the assistance of Claude Code (Anthropic; Claude Opus models) and reviewed by the authors; they will be deposited with the analysis code.

## SUPPLEMENTARY FIGURES

**Figure S1:**
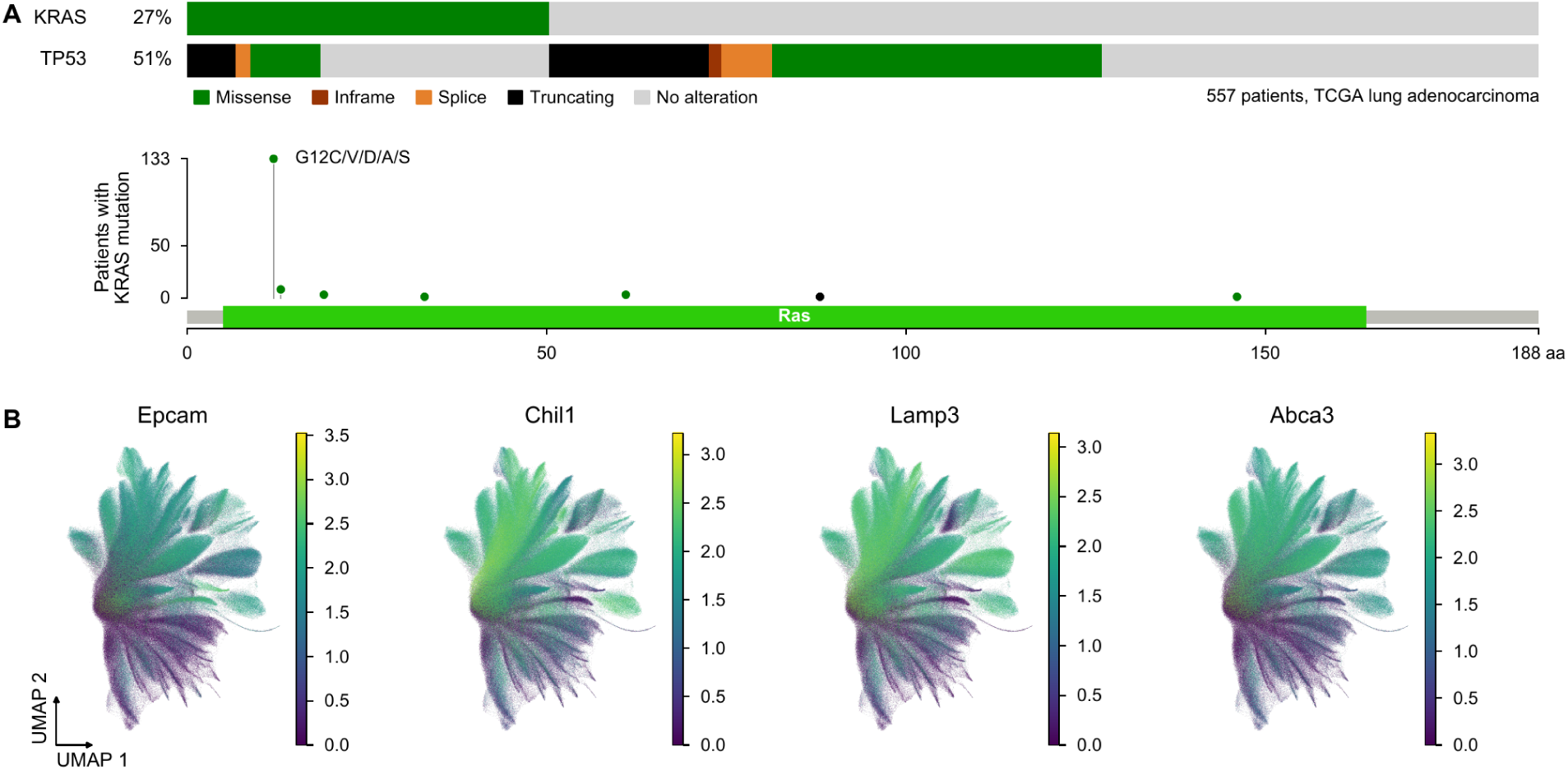
A) Distribution of *KRAS* driver mutations in human lung adenocarcinoma samples from TCGA. 27% have *KRAS* driver mutations. About a third of the *KRAS* mutated samples also carry *TP53* mutations. The majority of *KRAS* mutations are at amino acid position 12 (i.e. G12C/V/D/A/S). Data are from cBioPortal (Lung Adenocarcinoma, TCGA GDC 2025). B) UMAP plot for defining genes of LTCs

**Figure S2:**
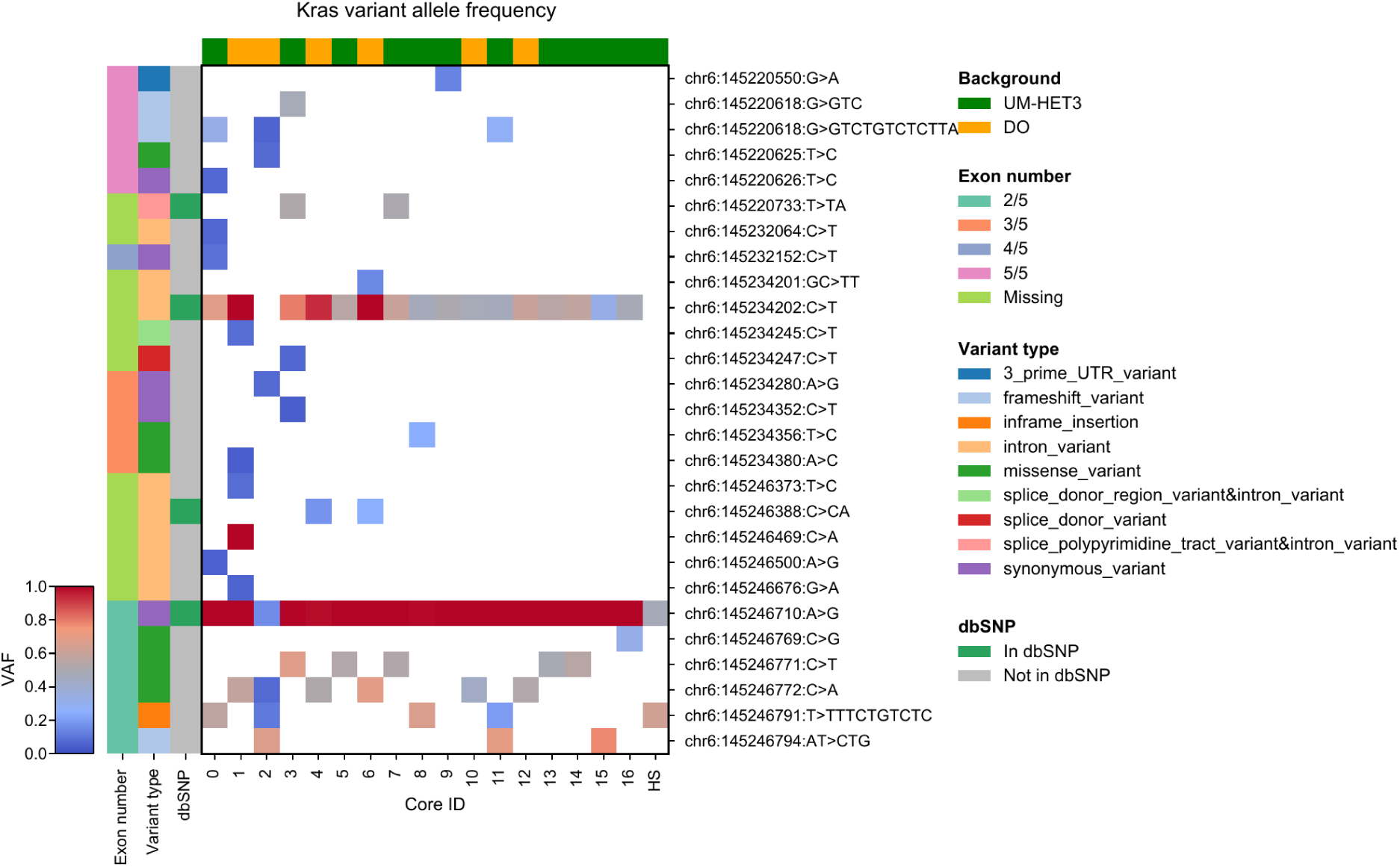
Variant allele frequency of every alteration observed in the *Kras* gene across the TMA cores.

**Figure S3:**
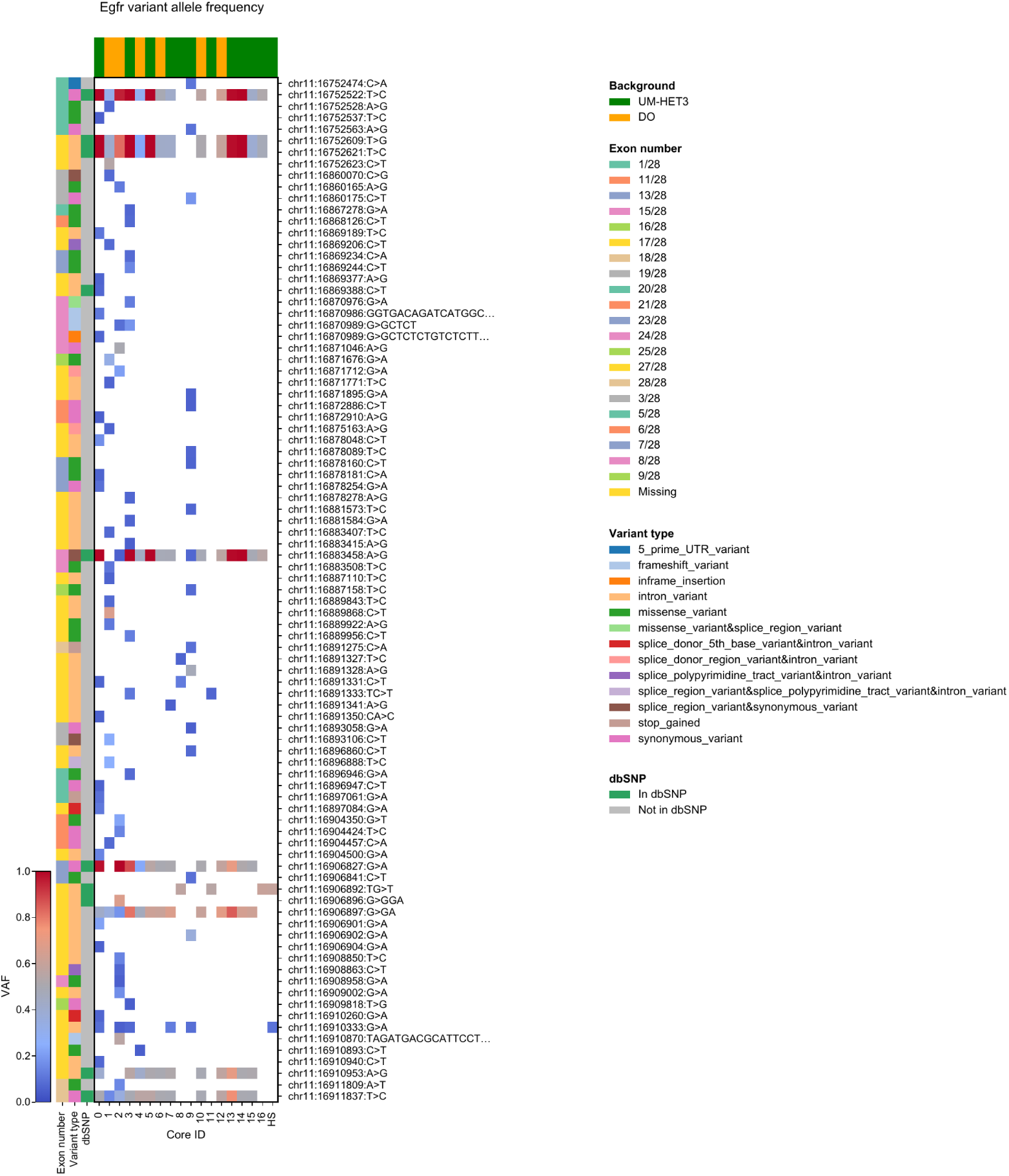
Variant allele frequency of every alteration observed in the *Egfr* gene across the TMA cores.

**Figure S4:**
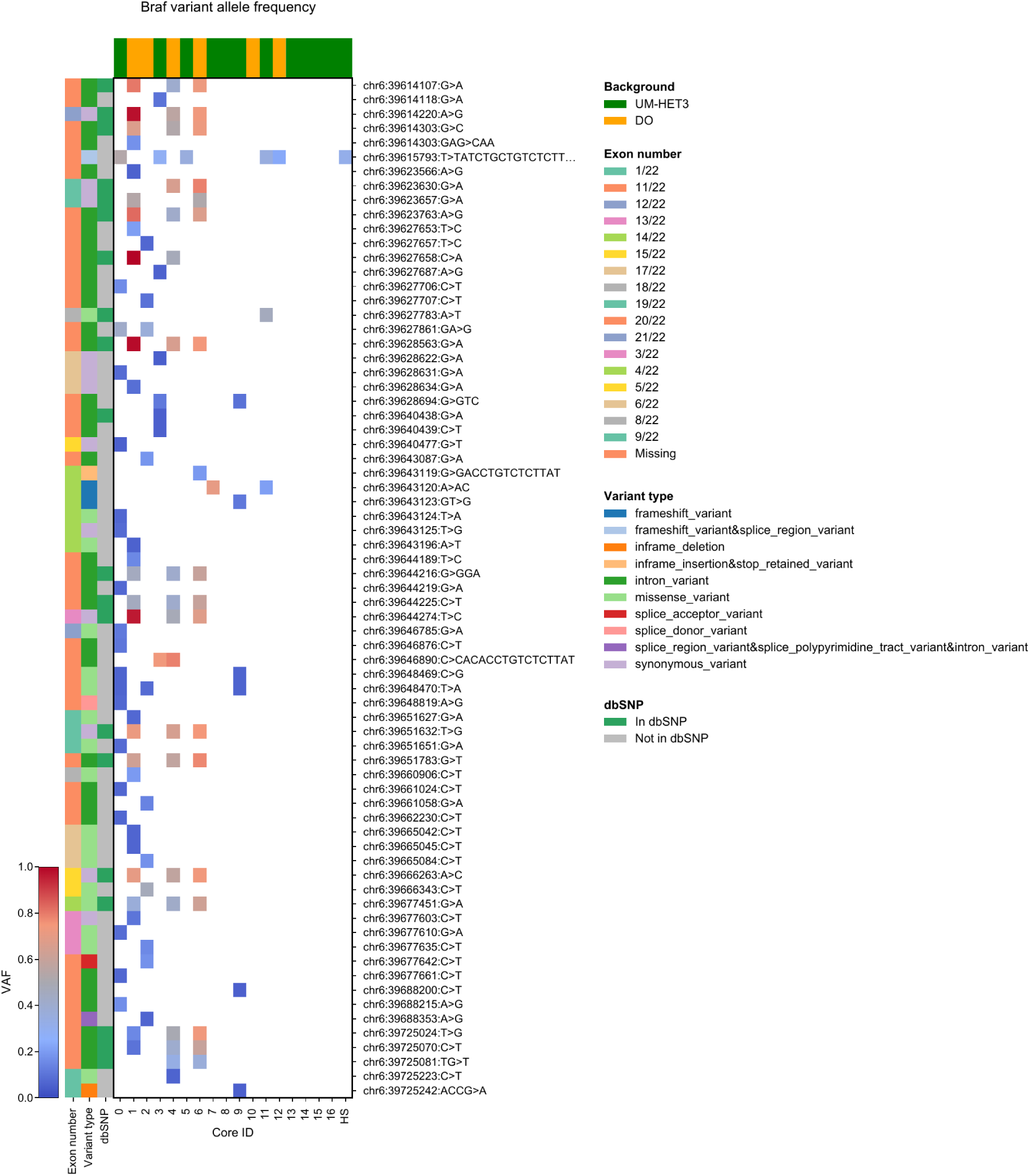
Variant allele frequency of every alteration observed in the *Braf* gene across the TMA cores.

**Figure S5:**
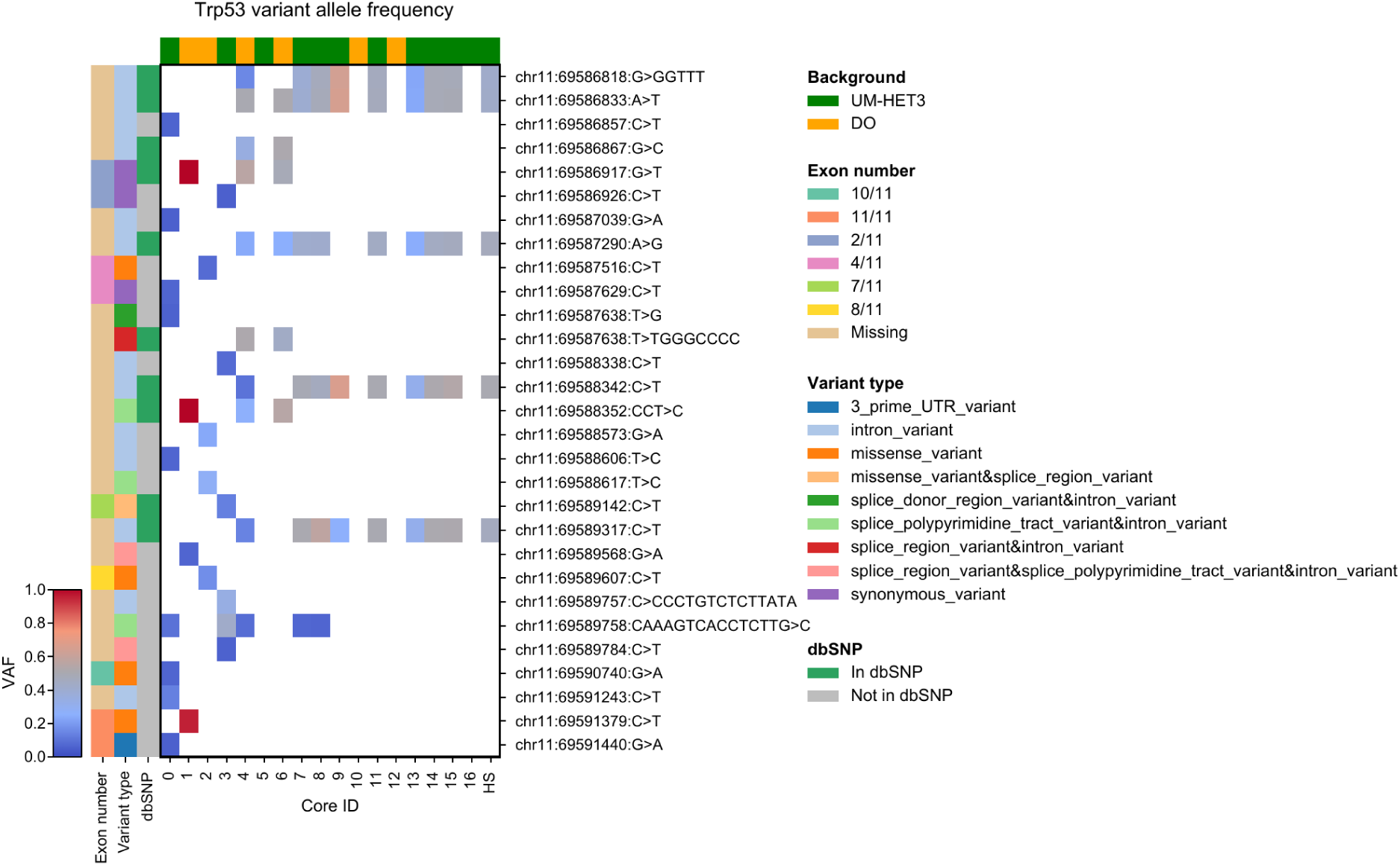
Variant allele frequency of every alteration observed in the *Trp53* gene across the TMA cores.

**Figure S6:**
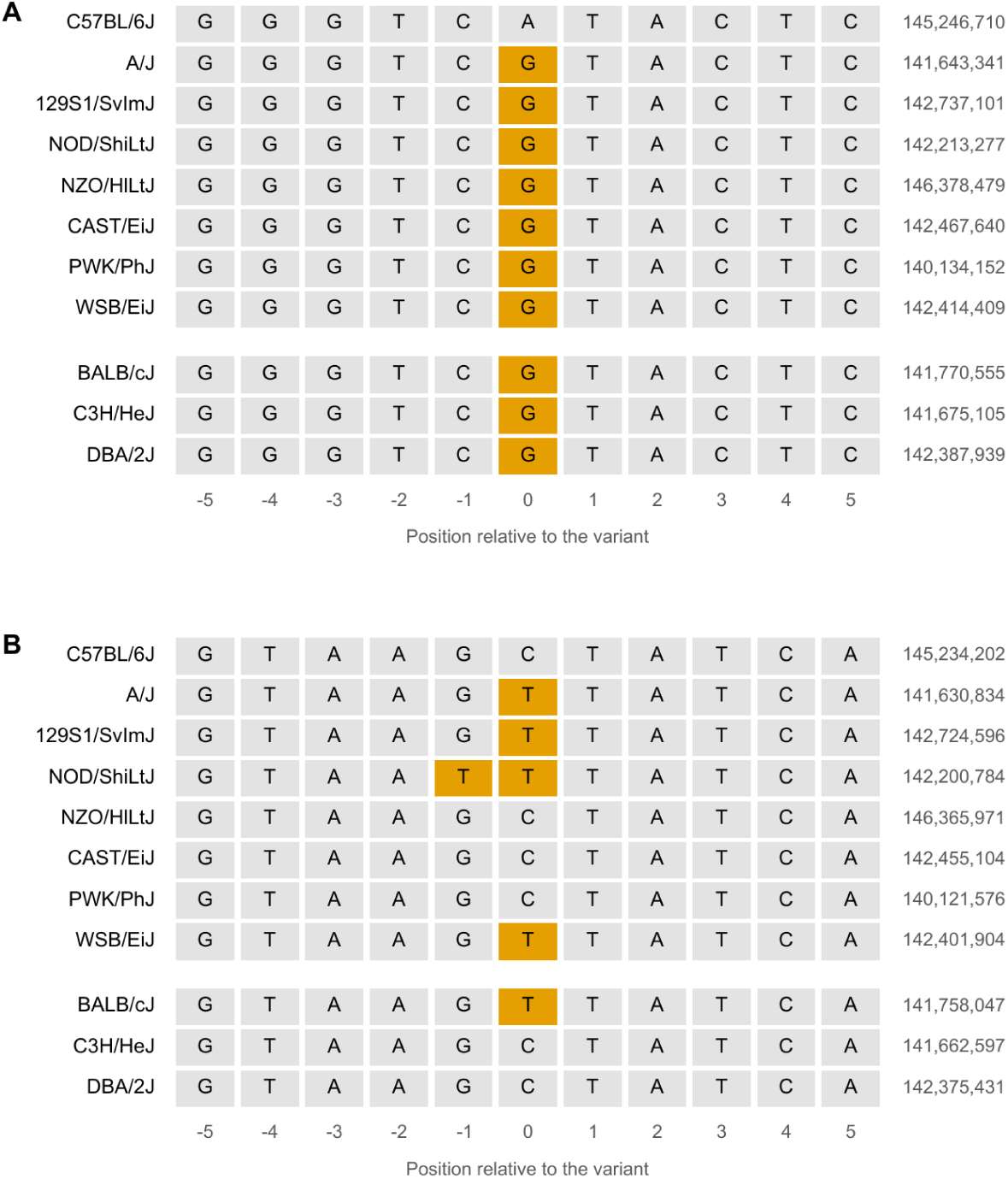
A) Alignment of *Kras* genomic locus *chr6:145246710:A>G* from mm10 across DO (top) and UM-HET3 (bottom) founder strains. The reference nucleotides are marked as gray, and bases that differ from C57BL/6J are colored. B) Alignment of *Kras* genomic locus *chr6:145234202:C>T* from mm10 across DO (top) and UM-HET3 (bottom) founder strains. The reference nucleotides are marked as gray, and bases that differ from C57BL/6J are colored. In both panels, bases are shown on the forward genomic strand at positions relative to the variant; numbers on the right give the position of the variant in each strain’s genome assembly.

**Figure S7:**
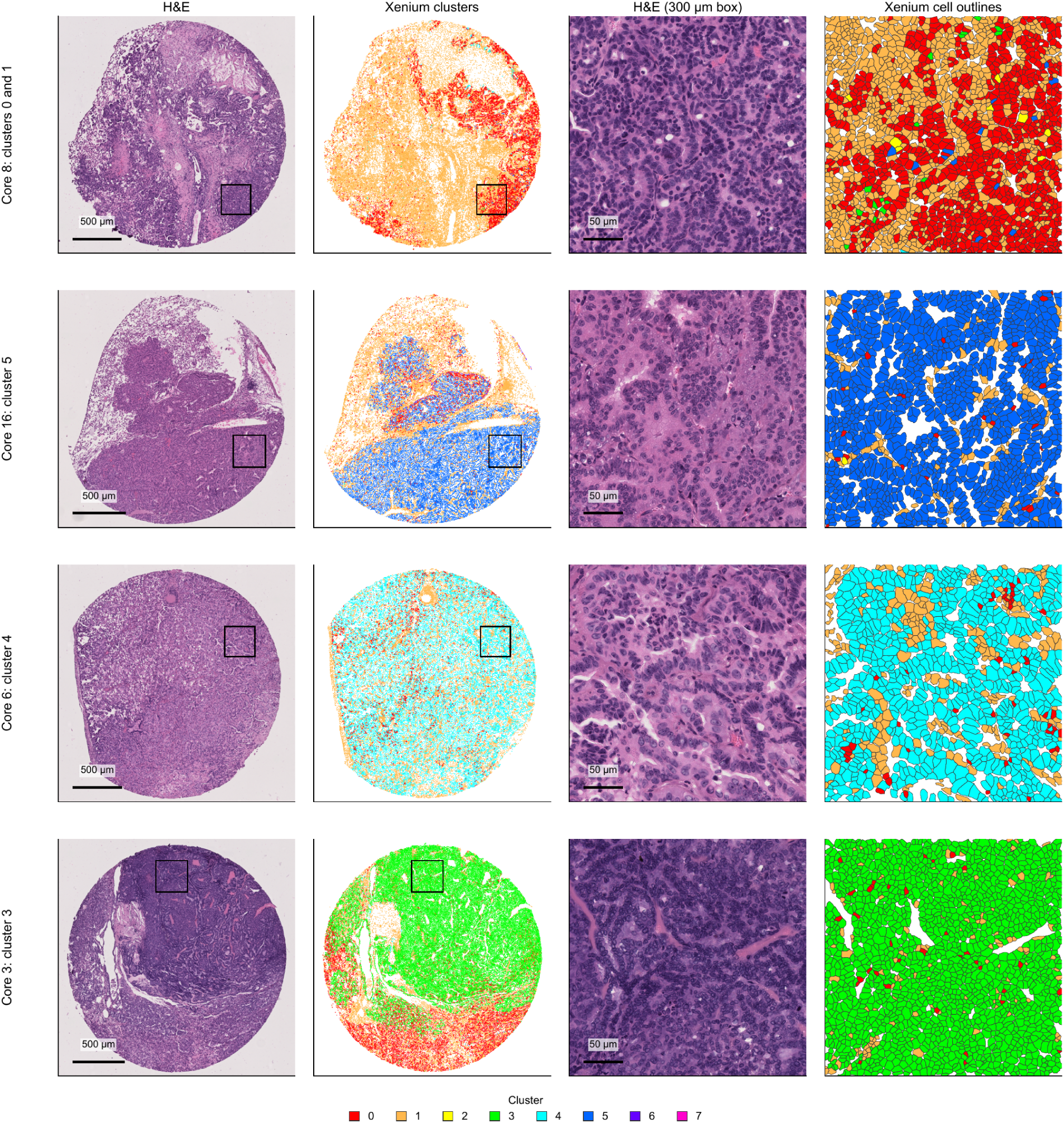
H&E and Xenium clusters on the same tissue section. Rows: core 8 (clusters 0 and 1), core 16 (cluster 5), core 6 (cluster 4) and core 3 (cluster 3). Left to right: H&E of the whole core, Xenium cells of the whole core colored by Leiden cluster, H&E of the boxed 300 µm region, and Xenium cell outlines of the approximate corresponding region, colored by cluster.

**Table S1.** Samples selected for Tissue Microarray.

| **Position** | **Mouse (inventory ID)** | **Cohort** | **Sex** | **Pathologist annotation** | **Xenium Core** | **Number of extra cuts for sequencing** |
|---|---|---|---|---|---|---|
| 1 | blank |  |  |  |  |  |
| 2 | Lung control | C57BL/6J-5weeks | **NA** | **-** |  |  |
| 3 | Spleen control | C57BL/6J-5weeks | **NA** | **-** |  |  |
| 4 | A-644-24 | UM-HET3 | M | Adenocarcinoma | 8 | - |
| 5 | A-823-24 | UM-HET3 | M | Adenocarcinoma | 5 | - |
| 6 | A-640-24 | UM-HET3 | M | Adenocarcinoma | 3 | 2 |
| 7 | A-503-24 | UM-HET3 | F | Adenocarcinoma | 0 | 2 |
| 8 | A-3662-23 | UM-HET3 | M | Adenocarcinoma | 15 | - |
| 9 | HET3-0065 | UM-HET3 | M | Adenocarcinoma | 13 | - |
| 10 | HET3-0074 | UM-HET3 | F | Adenocarcinoma | 11 | - |
| 11 | A-422-24 | UM-HET3 | M | Adenocarcinoma | 9 | - |
| 12 | SEN-DO-1257 | DO | M | Adenocarcinoma | 6 | - |
| 13 | **DO-1958** | DO | F | Adenocarcinoma | 4 | - |
| 14 | **DO-1958** | DO | F | Adenocarcinoma | 1 | - |
| 15 | HET3-0079 | UM-HET3 | M | Adenocarcinoma | 16 | - |
| 16 | HET3-0099 | UM-HET3 | M | Adenocarcinoma in adenoma | 14 | - |
| 17 | **SEN-DO-1286** | DO | M | Adenocarcinoma | 12 | - |
| 18 | **SEN-DO-1286** | DO | M | Adenocarcinoma | 10 | - |
| 19 | A-543-24 | UM-HET3 | F | Adenocarcinoma in adenoma | 7 | - |
| 20 | A-654-24 | UM-HET3 | M | Histiocytic sarcoma | HS | - |
| 21 | DO-2012 | DO | F | Adenoma | 2 | - |

## REFERENCES

1. Zhou, J., Xu, Y., Liu, J., Feng, L., Yu, J., and Chen, D. (2024). Global burden of lung cancer in 2022 and projections to 2050: Incidence and mortality estimates from GLOBOCAN. Cancer Epidemiol 93, 102693. 10.1016/j.canep.2024.102693.

2. LoPiccolo, J., Gusev, A., Christiani, D.C., and Jänne, P.A. (2024). Lung cancer in patients who have never smoked — an emerging disease. Nat Rev Clin Oncol 21, 121–146. 10.1038/s41571-023-00844-0.

3. Sedrak, M.S., and Cohen, H.J. (2023). The Aging-Cancer Cycle: Mechanisms and Opportunities for Intervention. J Gerontol A Biol Sci Med Sci 78, 1234–1238. 10.1093/gerona/glac247.

4. Laconi, E., Marongiu, F., and DeGregori, J. (2020). Cancer as a disease of old age: changing mutational and microenvironmental landscapes. Br J Cancer 122, 943–952. 10.1038/s41416-019-0721-1.

5. Groot, P.M., Wu, C.C., Carter, B.W., and Munden, R.F. (2018). The epidemiology of lung cancer. Transl Lung Cancer Res 7, 220–233. 10.21037/tlcr.2018.05.06.

6. Kersten, K., Visser, K.E., Miltenburg, M.H., and Jonkers, J. (2017). Genetically engineered mouse models in oncology research and cancer medicine. EMBO Mol Med 9, 137–153. 10.15252/emmm.201606857.

7. Miller, Y.E., Dwyer-Nield, L.D., Keith, R.L., Le, M., Franklin, W.A., and Malkinson, A.M. (2003). Induction of a high incidence of lung tumors in C57BL/6 mice with multiple ethyl carbamate injections. Cancer Lett 198, 139–144. 10.1016/s0304-3835(03)00309-4.

8. Lee, J.W., Komar, C.A., Bengsch, F., Graham, K., and Beatty, G.L. (2016). Genetically Engineered Mouse Models of Pancreatic Cancer: The KPC Model (LSL-Kras(G12D/+) ;LSL-Trp53(R172H/+) ;Pdx-1-Cre), Its Variants, and Their Application in Immuno-oncology Drug Discovery. Curr Protoc Pharmacol 73, 14.39.1-14.39.20. 10.1002/cpph.2.

9. Frille, A., Boeschen, M., Wirtz, H., Stiller, M., Bläker, H., and Laffert, M. (2024). TP53 co-mutations in advanced lung adenocarcinoma: comparative bioinformatic analyses suggest ambivalent character on overall survival alongside KRAS, STK11 and KEAP1 mutations. Front Oncol *14*, 1357583. 10.3389/fonc.2024.1357583.

10. Meuwissen, R., and Berns, A. (2005). Mouse models for human lung cancer. Genes Dev 19, 643 –664. 10.1101/gad.1284505.

11. Berndt, A., Cario, C.L., Silva, K.A., Kennedy, V.E., Harrison, D.E., Paigen, B., and Sundberg, J.P. (2011). Identification of fat4 and tsc22d1 as novel candidate genes for spontaneous pulmonary adenomas. Cancer Res 71, 5779–5791. 10.1158/0008-5472.CAN-11-1418.

12. Hershkovitz, D., Simon, E., Bick, T., Prinz, E., Noy, S., Sabo, E., Ben-Izhak, O., and Vieth, M. (2014). Adenoma and carcinoma components in colonic tumors show discordance for KRAS mutation. Hum Pathol 45, 1866–1871. 10.1016/j.humpath.2014.05.005.

13. Miller, R.A., Harrison, D.E., Astle, C.M., Floyd, R.A., Flurkey, K., Hensley, K.L., Javors, M.A., Leeuwenburgh, C., Nelson, J.F., Ongini, E., et al. (2007). An Aging Interventions Testing Program: study design and interim report. Aging Cell 6, 565–575. 10.1111/j.1474-9726.2007.00311.x.

14. Svenson, K.L., Gatti, D.M., Valdar, W., Welsh, C.E., Cheng, R., Chesler, E.J., Palmer, A.A., McMillan, L., and Churchill, G.A. (2012). High-resolution genetic mapping using the Mouse Diversity outbred population. Genetics 190, 437–447. 10.1534/genetics.111.132597.

15. Chan, J.E., Pan, C.-H., Rub, J., Guzman, G., Krause, K., Brown, E., Zhang, Z., Styers, H., Hartmann, G., Li, Z., et al. (2026). Critical role for a high-plasticity cell state in lung cancer. Nature 651, 231–241. 10.1038/s41586-025-09985-x.

16. Wolf, F.A., Hamey, F.K., Plass, M., Solana, J., Dahlin, J.S., Göttgens, B., Rajewsky, N., Simon, L., and Theis, F.J. (2019). PAGA: graph abstraction reconciles clustering with trajectory inference through a topology preserving map of single cells. Genome Biol 20, 59. 10.1186/s13059-019-1663-x.

17. Snyder, E.L., Watanabe, H., Magendantz, M., Hoersch, S., Chen, T.A., Wang, D.G., Crowley, D., Whittaker, C.A., Meyerson, M., Kimura, S., et al. (2013). Nkx2-1 represses a latent gastric differentiation program in lung adenocarcinoma. Mol Cell 50, 185–199. 10.1016/j.molcel.2013.02.018.

18. Yang, D., Jones, M.G., Naranjo, S., Rideout, W.M., Min, K.H. (Joseph), Ho, R., Wu, W., Replogle, J.M., Page, J.L., Quinn, J.J., et al. (2022). Lineage tracing reveals the phylodynamics, plasticity, and paths of tumor evolution. Cell 185, 1905–1923.e25. 10.1016/j.cell.2022.04.015.

19. Chen, R.J., Ding, T., Lu, M.Y., Williamson, D.F.K., Jaume, G., Song, A.H., Chen, B., Zhang, A., Shao, D., Shaban, M., et al. (2024). Towards a general-purpose foundation model for computational pathology. Nat Med 30, 850–862. 10.1038/s41591-024-02857-3.

20. Fritz, J.M., Dwyer-Nield, L.D., Russell, B.M., and Malkinson, A.M. (2010). The Kras mutational spectra of chemically induced lung tumors in different inbred mice mimics the spectra of KRAS mutations in adenocarcinomas in smokers versus nonsmokers. J Thorac Oncol 5, 254–257. 10.1097/JTO.0b013e3181c8ce04.

21. Skoulidis, F., Li, B.T., Dy, G.K., Price, T.J., Falchook, G.S., Wolf, J., Italiano, A., Schuler, M., Borghaei, H., Barlesi, F., et al. (2021). Sotorasib for Lung Cancers with KRAS p.G12C Mutation. N Engl J Med *384*, 2371–2381. 10.1056/NEJMoa2103695.

22. Hong, D.S., Fakih, M.G., Strickler, J.H., Desai, J., Durm, G.A., Shapiro, G.I., Falchook, G.S., Price, T.J., Sacher, A., Denlinger, C.S., et al. (2020). KRASG12C Inhibition with Sotorasib in Advanced Solid Tumors. N Engl J Med 383, 1207–1217. 10.1056/NEJMoa1917239.

23. Planchard, D., Besse, B., Groen, H.J.M., Souquet, P.-J., Quoix, E., Baik, C.S., Barlesi, F., Kim, T.M., Mazieres, J., Novello, S., et al. (2016). Dabrafenib plus trametinib in patients with previously treated BRAF(V600E)-mutant metastatic non-small cell lung cancer: an open-label, multicentre phase 2 trial. Lancet Oncol 17, 984–993. 10.1016/S1470-2045(16)30146-2.

24. Planchard, D., Smit, E.F., Groen, H.J.M., Mazieres, J., Besse, B., Helland, Å., Giannone, V., D’Amelio, A.M., Zhang, P., Mookerjee, B., et al. (2017). Dabrafenib plus trametinib in patients with previously untreated BRAFV600E-mutant metastatic non-small-cell lung cancer: an open-label, phase 2 trial. Lancet Oncol 18, 1307–1316. 10.1016/S1470-2045(17)30679-4.

25. Aitken, S.J., Connor, F., Feig, C., Rayner, T.F., Lukk, M., Luft, J., Aitken, S., Arnedo-Pac, C., Hayes, J.F., Nicholson, M.D., et al. (2026). Genetic background sets the trajectory of experimental cancer evolution. Nature 657, 1035–1044. 10.1038/s41586-026-10821-z.

26. Jones, M.G., Sun, D., Min, K.H.J., Colgan, W.N., Wang, H., Török, T., Ribeiro, J., Xue, J., Cardoso, E.C., Rong, Y., et al. (2026). Spatiotemporal lineage tracing reveals the dynamic spatial architecture of tumor growth and metastasis. Nat Genet 58, 2398–2410. 10.1038/s41588-026-02739-z.

27. Skoulidis, F., Byers, L.A., Diao, L., Papadimitrakopoulou, V.A., Tong, P., Izzo, J., Behrens, C., Kadara, H., Parra, E.R., Canales, J.R., et al. (2015). Co-occurring genomic alterations define major subsets of KRAS-mutant lung adenocarcinoma with distinct biology, immune profiles, and therapeutic vulnerabilities. Cancer Discov 5, 860–877. 10.1158/2159-8290.CD-14-1236.

28. Renne, R., Brix, A., Harkema, J., Herbert, R., Kittel, B., Lewis, D., March, T., Nagano, K., Pino, M., Rittinghausen, S., et al. (2009). Proliferative and nonproliferative lesions of the rat and mouse respiratory tract. Toxicol Pathol 37, 5S–73S. 10.1177/0192623309353423.

29. Bankhead, P., Loughrey, M.B., Fernández, J.A., Dombrowski, Y., McArt, D.G., Dunne, P.D., McQuaid, S., Gray, R.T., Murray, L.J., Coleman, H.G., et al. (2017). QuPath: Open source software for digital pathology image analysis. Sci Rep 7, 16878. 10.1038/s41598-017-17204-5.

30. Cerami, E., Gao, J., Dogrusoz, U., Gross, B.E., Sumer, S.O., Aksoy, B.A., Jacobsen, A., Byrne, C.J., Heuer, M.L., Larsson, E., et al. (2012). The cBio cancer genomics portal: an open platform for exploring multidimensional cancer genomics data. Cancer Discov 2, 401–404. 10.1158/2159-8290.CD-12-0095.

31. Lu, M.Y., Williamson, D.F.K., Chen, T.Y., Chen, R.J., Barbieri, M., and Mahmood, F. (2021). Data-efficient and weakly supervised computational pathology on whole-slide images. Nat Biomed Eng 5, 555–570. 10.1038/s41551-020-00682-w.

32. Behera, S., Catreux, S., Rossi, M., Truong, S., Huang, Z., Ruehle, M., Visvanath, A., Parnaby, G., Roddey, C., Onuchic, V., et al. (2025). Comprehensive genome analysis and variant detection at scale using DRAGEN. Nat Biotechnol 43, 1177–1191. 10.1038/s41587-024-02382-1.

33. McLaren, W., Gil, L., Hunt, S.E., Riat, H.S., Ritchie, G.R.S., Thormann, A., Flicek, P., and Cunningham, F. (2016). The Ensembl Variant Effect Predictor. Genome Biol 17, 122. 10.1186/s13059-016-0974-4.

34. Chang, M.T., Asthana, S., Gao, S.P., Lee, B.H., Chapman, J.S., Kandoth, C., Gao, J., Socci, N.D., Solit, D.B., Olshen, A.B., et al. (2016). Identifying recurrent mutations in cancer reveals widespread lineage diversity and mutational specificity. Nat Biotechnol 34, 155–163. 10.1038/nbt.3391.

35. Chang, M.T., Bhattarai, T.S., Schram, A.M., Bielski, C.M., Donoghue, M.T.A., Jonsson, P., Chakravarty, D., Phillips, S., Kandoth, C., Penson, A., et al. (2018). Accelerating Discovery of Functional Mutant Alleles in Cancer. Cancer Discov 8, 174–183. 10.1158/2159-8290.CD-17-0321.

36. Bandlamudi, C., Muldoon, D., de Bruijn, I., Zhang, M., Gormally, M.V., Harrold, E.C., Nandakumar, S., Smith, S.A., Jeng, M.Y., Woods, S., et al. (2026). Cancer type-specific variation in patterns of driver alterations across 50,000 tumors. Cancer Cell 44, 1045–1062.e6. 10.1016/j.ccell.2026.03.003.

37. Landrum, M.J., Lee, J.M., Benson, M., Brown, G.R., Chao, C., Chitipiralla, S., Gu, B., Hart, J., Hoffman, D., Jang, W., et al. (2018). ClinVar: improving access to variant interpretations and supporting evidence. Nucleic Acids Res 46, D1062–D1067. 10.1093/nar/gkx1153.

38. Griffith, M., Spies, N.C., Krysiak, K., McMichael, J.F., Coffman, A.C., Danos, A.M., Ainscough, B.J., Ramirez, C.A., Rieke, D.T., Kujan, L., et al. (2017). CIViC is a community knowledgebase for expert crowdsourcing the clinical interpretation of variants in cancer. Nat Genet 49, 170–174. 10.1038/ng.3774.

39. Traag, V.A., Waltman, L., and Van Eck, N.J. (2019). From Louvain to Leiden: guaranteeing well-connected communities. Sci Rep 9, 5233. 10.1038/s41598-019-41695-z.

40. Haghverdi, L., Büttner, M., Wolf, F.A., Buettner, F., and Theis, F.J. (2016). Diffusion pseudotime robustly reconstructs lineage branching. Nat Methods 13, 845–848. 10.1038/nmeth.3971.

41. Wolf, F.A., Angerer, P., and Theis, F.J. (2018). SCANPY: large-scale single-cell gene expression data analysis. Genome Biol 19, 15. 10.1186/s13059-017-1382-0.

42. Cancer Genome Atlas Research Network, Weinstein, J.N., Collisson, E.A., Mills, G.B., Shaw, K.R.M., Ozenberger, B.A., Ellrott, K., Shmulevich, I., Sander, C., and Stuart, J.M. (2013). The Cancer Genome Atlas Pan-Cancer analysis project. Nat Genet *45*, 1113–1120. 10.1038/ng.2764.

43. Carlson, M. (2024). org.Hs.eg.db: Genome wide annotation for Human. Version 3.20.0 (Bioconductor).

44. Liberzon, A., Birger, C., Thorvaldsdóttir, H., Ghandi, M., Mesirov, J.P., and Tamayo, P. (2015). The Molecular Signatures Database (MSigDB) hallmark gene set collection. Cell Syst 1, 417–425. 10.1016/j.cels.2015.12.004.

